# An essential RNA polymerase-binding protein mimics DNA to suppress promoter independent transcription in Actinobacteria

**DOI:** 10.64898/2026.12.17.774661

**Authors:** Allison Fay, Barbara Bosch, Mirjana Lilic, Alexander Talaie, Frank Tucci, Emilee Barnard, Ruchi Patel, Katharine Allard, Zhuoning Li, Mara Monetti, Neeman Mohibullah, Paul Dominic B. Olinares, Yukti Dhingra, Manoj Kandpal, Seth A. Darst, Elizabeth A. Campbell, Michael S. Glickman

**Affiliations:** Laboratory of Molecular Pathogenesis, The Rockefeller University, New York, NY 10065, USA; Laboratory of Molecular Biophysics, The Rockefeller University, New York, NY 10065, USA; Laboratory of Mass Spectrometry and Gaseous Ion Chemistry, The Rockefeller University, New York; Center for Clinical and Translational Science, Rockefeller University Hospital, New York, New York, USA. NY 10065, USA; Proteomics and Metabolomics Core Facility, Memorial Sloan Kettering Cancer Center; Immunology Program, Sloan Kettering Institute, Memorial Sloan Kettering Cancer Center; BCMB Graduate Program, Weill Cornell Graduate School; Integrated Genomics Operation, Memorial Sloan Kettering Cancer Center

**Author notes:** **Correspondence to**: Elizabeth Campbell Michael S. Glickman. Allison Fay, Barbara Bosch, Mirjana Lilic are co-first authors, equal contribution (please see the author contribution section for specific contributions). EAC and MSG are co-corresponding authors, equal contribution.

## Abstract

All transcription in cellular organisms is catalyzed by multisubunit DNA-dependent RNA polymerases (RNAP). In bacteria, promoter specificity of core RNAP (α_2_ββ’ω) transcription is governed by σ factors, but the core enzyme can also bind DNA non-specifically and is catalytically competent for RNA synthesis. Such σ-independent core-initiated transcription could generate anti-sense RNA and R-loops, but outside of γ-proteobacteria such as *E. coli*, factors that prevent this nonspecific initiation are unknown. Here, we identify AstA (<u>A</u>ctinobacterial <u>s</u>uppressor of transcription), an RNAP-associated protein essential for mycobacterial viability that suppresses genome-wide nonspecific transcription initiation by core enzyme *in vivo*, including at genomic sites of topological stress. *In vitro*, AstA selectively blocks core-dependent transcription while having no effect on σ^A^-holoenzyme promoter-specific transcription. Structural analysis reveals that AstA engages *Mycobacterium tuberculosis* RNAP through a bipartite interaction: binding at a cleft between the shelf and jaw domains and inserting a long acidic loop into the active site cleft, mimicking and competing with DNA. Our data identify a new mechanism governing the specificity of gene expression in which a DNA mimic protein dampens the non-specific transcription of core RNAP *in vitro* and *in vivo*, thereby guarding transcriptional fidelity, acting in parallel to promoter-specificity factors.

## Introduction

Transcription is an essential process in all cellular organisms. Bacterial transcription is executed by multi-subunit RNA polymerases (RNAPs) that have a conserved core structure (α_2_ββ’ω)^1^. The bacterial transcription cycle consists of initiation, promoter escape, elongation with possible pausing, termination and recycling^2^. To initiate transcription, promoter-specific σ factors bind core RNAP to form the holoenzyme that is then directed to specific promoter elements on the bacterial chromosome. However, it has been known since the initial discovery of RNAP that core RNAP can bind DNA non-specifically and perform RNA synthesis, particularly at nicks, gaps, or AT-rich regions, indicating that the core enzyme is catalytically competent for transcription and that this activity is independent of DNA sequence^3–5^.

Such nonspecific core-initiated transcription can generate antisense RNA, internal transcripts, and R-loops, which were once largely regarded as transcriptional noise but are now recognized as important sources of both regulatory activity and genome instability^6–8^. In some cases, antisense and internal transcripts provide adaptive benefits such as gene expression regulation^9^ and transcription-coupled DNA repair^10^. However, pervasive transcription also imposes fitness costs as synthesis and turnover of unnecessary RNAs consumes cellular resources and may interfere with specific, σ-directed transcription.

In *E. coli*, the Sw2/Snf2 adenosine triphosphatase (ATPase) RapA^11,12^ targets RNAP-core DNA complexes in the post-termination state and displaces the RNAP in an ATP-hydrolysis-dependent manner^8,13^. RapA has been shown to help control cytotoxic R-loop formation *in vivo*, likely by suppressing nonspecific, RNAP-core-mediated transcription originating from post-termination RNAP^8^. However, *rapA* is primarily a proteobacterial gene (confined mainly in γ-proteobacteria) and acts as post-termination factor; how nonspecific, RNAP-core-mediated transcription is suppressed in other bacterial phyla is unknown.

Apart from the transcriptional specificity conferred by σ -dependent promoter recognition, suppression of non-specific transcription post initiation is an additional well characterized mechanism. Rho, a hexameric ATP-dependent RNA translocase, terminates transcription of nonspecific untranslated RNAs, thereby reducing nonspecific RNAs in the cell^14–16^. The RNase H system also acts post-transcriptionally to degrade RNA-DNA hybrids that can arise from nonspecific transcription^17^. However, Rho enhances transcriptional specificity by acting after RNA synthesis has begun but does not provide quality control at the initiation stage. Initiation quality control is likely to be important for transcriptional specificity, particularly in the context of DNA topology or other factors that affect DNA duplex melting in all organisms. For example, negative supercoiling can promote transcription initiation from otherwise weak or cryptic promoters^18^. Thus, negative supercoiling may create a permissive transcriptional environment that increases the potential for antisense transcription, exposing an unexplored regulatory gap at the level of transcription initiation.

Transcription remains much better characterized in *E. coli* than in Actinobacteria such as *Mycobacterium tuberculosis* . Although the general architecture is conserved, the *M. tuberculosis* RNAP differs from *E. coli* RNAP structurally and in its requirement for the lineage-specific factors CarD and RbpA, which bind RNAP and modulate open-complex stability and transcription initiation^19–23^. These differences suggest that mechanisms identified in *E. coli* cannot directly be extrapolated to Actinobacteria. This distinction is particularly relevant to RNAP since rifamycins, cornerstone antibiotics in the treatment of tuberculosis and non-tuberculous mycobacteria, target the bacterial RNAP and inhibits promoter escape^24^.

Understanding how transcription is regulated in actinobacteria may therefore reveal regulatory mechanisms absent in *E. coli* and identify new vulnerabilities or targets for antimycobacterial drug development. More broadly, identifying mechanisms that suppress spurious transcription at initiation increases our understanding of how organisms guard against transcriptional infidelity.

Here, we identify AstA (<u>A</u>ctinobacterial <u>s</u>uppressor of transcription), an RNAP-associated protein essential for mycobacterial viability that guards against genome-wide nonspecific transcription initiation *in vivo*, including at sites with predicted negative supercoiling. *In vitro* and *in vivo*, AstA selectively blocks core-dependent transcription while having no effect on σ-holoenzyme promoter-specific transcription.

The cryo-EM structure of AstA bound to RNAP reveals AstA inserts a long acidic N-terminus into the main channel, mimicking and competing with DNA. Our data identify a new mechanism of transcriptional specificity by which a DNA mimic protein dampens the intrinsic nonspecific DNA binding of core RNAP, thereby maintaining transcriptional fidelity at initiation, acting in parallel to promoter specificity factors.

## Results

### AstA is a previously unrecognized Actinobacterial RNAP interacting protein

We investigated the proteins that associate with *M. tuberculosis* RNAP using a recently developed nanobody based proximity proteomics system^25^. We inserted an ALFA epitope tag at the Nterminus of the β subunit of *M. tuberculosis* RNAP and executed Nanobody-ALFA-TurboID biotin-based proximity proteomics with and without the RNAP inhibitor Rifampin to capture RNAP associated proteins acting during early transcription (Figure 1A). Quantitative mass spectroscopy of biotinylated proteins from lysates revealed known components and interactors of RNAP but also included a protein of unknown function (Erdman_2962, encoded by *rv2699c* in the reference H37Rv genome) that was the most strongly enriched proximity hit in the +Rifampin condition (Figure 1B, Table S1). We named this protein AstA (see below), but its association with mycobacterial RNAP was previously unrecognized and its function obscure.

**Figure 1.**
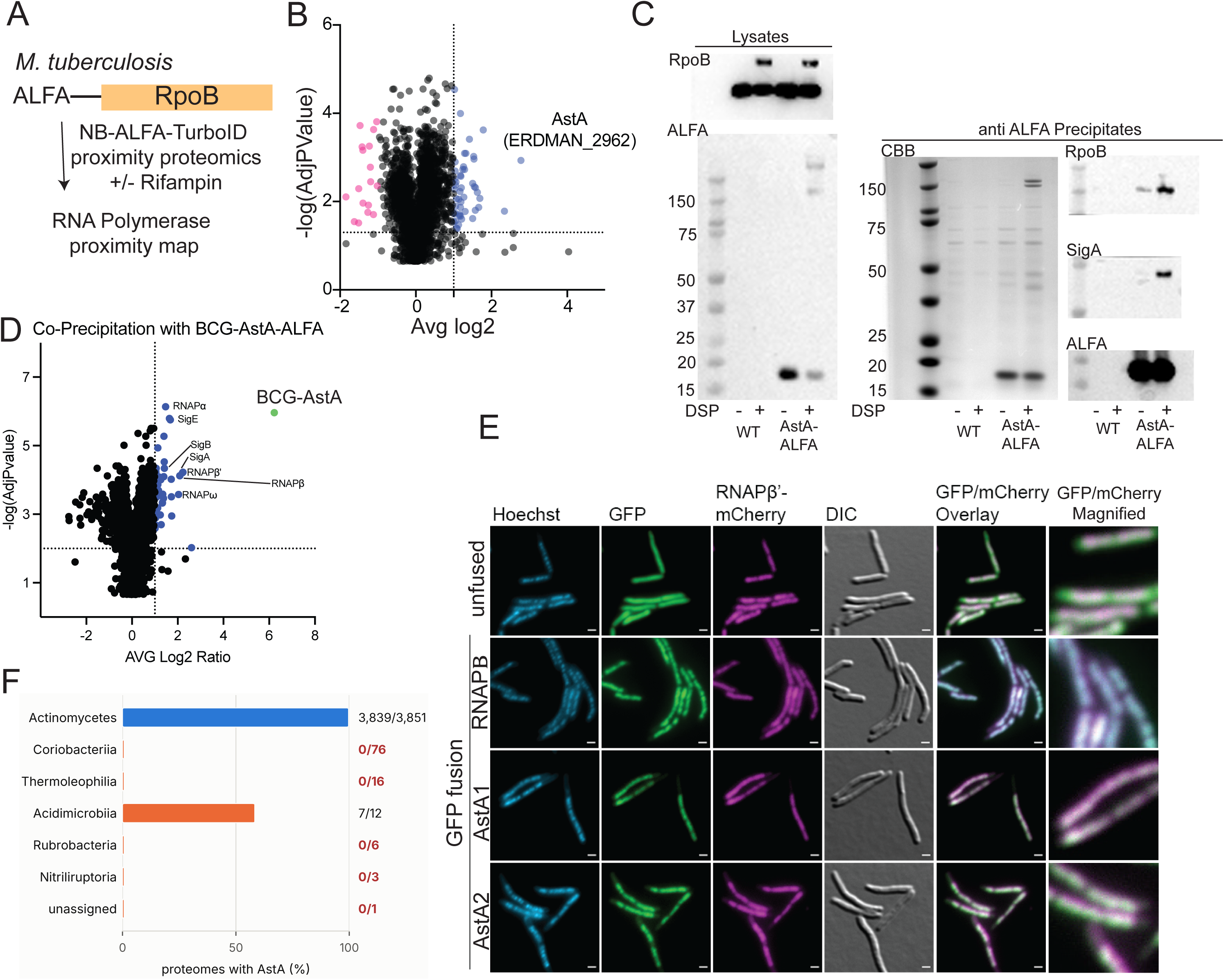
AstA is a new essential component of Mycobacterial RNAP **A.** Schematic of the proximity labeling approach using an ALFA tagged *rpoB* gene encoding the β subunit of RNAP. TurboID-Nanobody based proximity proteomics was performed with and without Rifampin in *M. tuberculosis* as described in^25^. **B.** Volcano plot of proximity labeling ALFA-RpoB with Rifampin compared to no Rifampin. Blue dots represent proteins with Log_2_ fold-change > 1 and -log(Adjusted Pvalue) > 1.3. Magenta dots represent proteins with Log_2_ fold-change < -1 and -log(Adjusted Pvalue) > 1.3. Dot corresponding to Erdman_2962 (Mtb-AstA) is labeled. **C.** AstA associates with RNAP in mycobacterial cells. ALFA tag immunoprecipitation of BCG-AstA-ALFA. Lysate panel: immunoblot of lysates made from wildtype or MGM7736 (BCG-AstA-ALFA expressing) with and without DSP crosslinking (indicated by +/- below the panels), probed with ALFA tag nanobody (lower panel) or RNAPβ (upper panel). Precipitates panel: Coomassie (CBB) stained gel of NB_ALFA_ precipitated eluates or immunoblots of the same affinity purifications probed with anti-RNAPβ (top), anti-SigA (middle), or NB_ALFA_ (bottom) with DSP crosslinking indicated. **D.** Volcano plot of ALFA tag immunoprecipitation of DSP-crosslinked lysates from MGM7736 (AstA-ALFA vs WT. Blue dots represent proteins with Log2 fold-change >1 and -log(Adjusted Pvalue) > 1.3. Selected components of RNAP are labeled and AstA is in green. **E.** Colocalization of AstA with RNAP in *M. smegmatis*. Top row: AFM2045 (free GFP, RNAPβ‘-mCherry), middle top row: MGM7794 (RNAPβ-GFP, RNAPβ’-mCherry), middle bottom row: MGM7775 (Δ*astA2*, *astA1*-GFP, RNAPβ’-mCherry), bottom: MGM7776 (Δ*astA1*, *astA2*-GFP, RNAPβ’-mCherry). **F.** AstA is an Actinobacterial protein. Percentage of actinobacterial reference proteomes in each class containing a DUF4193 (PF13834) family member (blue, class Actinomycetes; orange, other classes). Numbers on the right give proteomes containing AstA over proteomes searched; zeros in red. n = 3,965 proteomes (UniProt, BUSCO ≥ 50%). The underlying search was not taxonomically restricted to Actinobacteria.. See Supplementary Data Files 1 and 2 for organismal identities.

To confirm a direct AstA-RNAP interaction, we expressed AstA-ALFA in *Mycobacterium bovis* BCG (BCG) and affinity purified BCG-AstA with and without the protein crosslinker DSP. Although AstA is expressed and efficiently purified from lysates of logarithmically growing mycobacterial cells independent of crosslinking, copurification with RNAP, detected by immunoblots using antibodies to RpoB and SigA, was only detected with crosslinking (Figure 1C), thereby explaining why this protein has not been previously identified in purifications of RNAP. Mass spectrometry of affinity purified AstA-ALFA with DSP identified all components of core RNAP, the housekeeping sigma factors σ^A^, σ^B^, and the ECF sigma factor σ^E^ (Figure 1D, Table S2).

Next, we established AstA and RNAP’s subcellular colocalization*. Mycobacterium smegmatis*, the nonpathogenic rapidly growing mycobacterium, contains two paralogous copies of AstA, encoded by *MSmeg_2763* (95% amino acid identity to *M. tuberculosis* AstA, MTb-AstA, named MSm-AstA1) and *MSmeg_5328* (62.2% AA identity, named MSm-AstA2). To determine the subcellular distribution of AstA in living mycobacterial cells, we visualized fully functional GFP fusions to the RNAP β subunit, MSm-AstA1, or MSm-AstA2 in an *M. smegmatis* strain expressing a fully functional mCherry fusion to the β’ subunit to mark the distribution of RNAP. Fluorescence microscopy revealed the previously reported^25^ nucleoid pattern of RNAP in the mCherry channel, but free GFP localized diffusely in the cytoplasm (Figure 1E). GFP fusions to RNAP β colocalized with β’ on the nucleoid, as did GFP fusions to both paralogs of AstA (Figure 1E), suggesting that AstA localizes in the nucleoid and consistent with our finding that it binds to RNAP.

AstA is a member of the DUF4193 family (Pfam PF13834). To assess how widely AstA is distributed, we queried UniProt^26^ and InterPro^27^ and found it is only in the actinobacterial clade. Within the class Actinomycetes, AstA is essentially universal, present in 3,839 of 3,851 reference proteomes (99.7%), and found in all 24 orders of the class. Outside the Actinomycetes, it was only detected in Acidimicrobiia (Figure 1F).

### AstA is essential for mycobacterial viability

To determine whether AstA is required for Mycobacterial viability, as is every subunit of the RNAP complex, including initiation factors, σ^A^, CarD and RbpA^19,20,28^, we took a genetic approach in the slow-growing mycobacterium *M. bovis BCG* and in the faster-growing nonpathogenic mycobacterial model^29^ *M. smegmatis*. In BCG, we deleted the chromosomal copy of *astA* while providing a second copy at the phage L5 integration site. To test essentiality, we used L5 integrase catalyzed marker switching to exchange the L5 complementing AstA with plasmids encoding nothing or *M. tuberculosis* AstA. BCG was not viable without *astA* but was fully viable when *M. tuberculosis astA* was exchanged for the L5 *astA* (Figure S1A). In *M. smegmatis*, either Msm-AstA1 or Msm-AstA2 was individually nonessential for viability. However, we created *M. smegmatis* Δ*astA1*Δ*astA2 attb*::*astA1* and found that at least one copy of AstA was required for viability, that ALFA tagged *astA* supported viability, and that *Mtb-astA* was fully functional in *M. smegmatis* as the only copy encoding AstA, confirming cross species functional conservation (Figure S1B). Finally, depletion of AstA-ALFA with CRISPRi in *M. bovis BCG* depleted AstA protein by 44 hours (Figure S1C) arrested growth in liquid culture (Figure S1D), consistent with prior genome wide predictions of essentiality^30^. These results demonstrate that AstA is essential for cellular viability in both fast and slow growing mycobacteria.

### AstA is a DNA mimic

To provide clues into AstA function and its interaction with RNAP, we resolved a cryo-EM structure of the *M. tuberculosis* RNAP holoenzyme (α₂, β, β′, ω, σA, and RbpA; RNAP-holo) bound to MTb-AstA to 3.1 Å nominal resolution (Figure 2A, Figure S2 and Table S3). To compare AstA’s interaction with RNAP-holo versus core enzyme, we also determined the structure of *M. tuberculosis* RNAP core (α₂, β, β′, ω; RNAP-core) bound to AstA (Figure S3). The AstA-RNAP-holo and AstA-RNAP-core interactions were essentially identical (Figure S4), so we used the RNAP-holo/AstA structure in our analysis going forward due to the higher resolution and more complete modeling of AstA (Figure S4 and Table S3).

**Figure 2.**
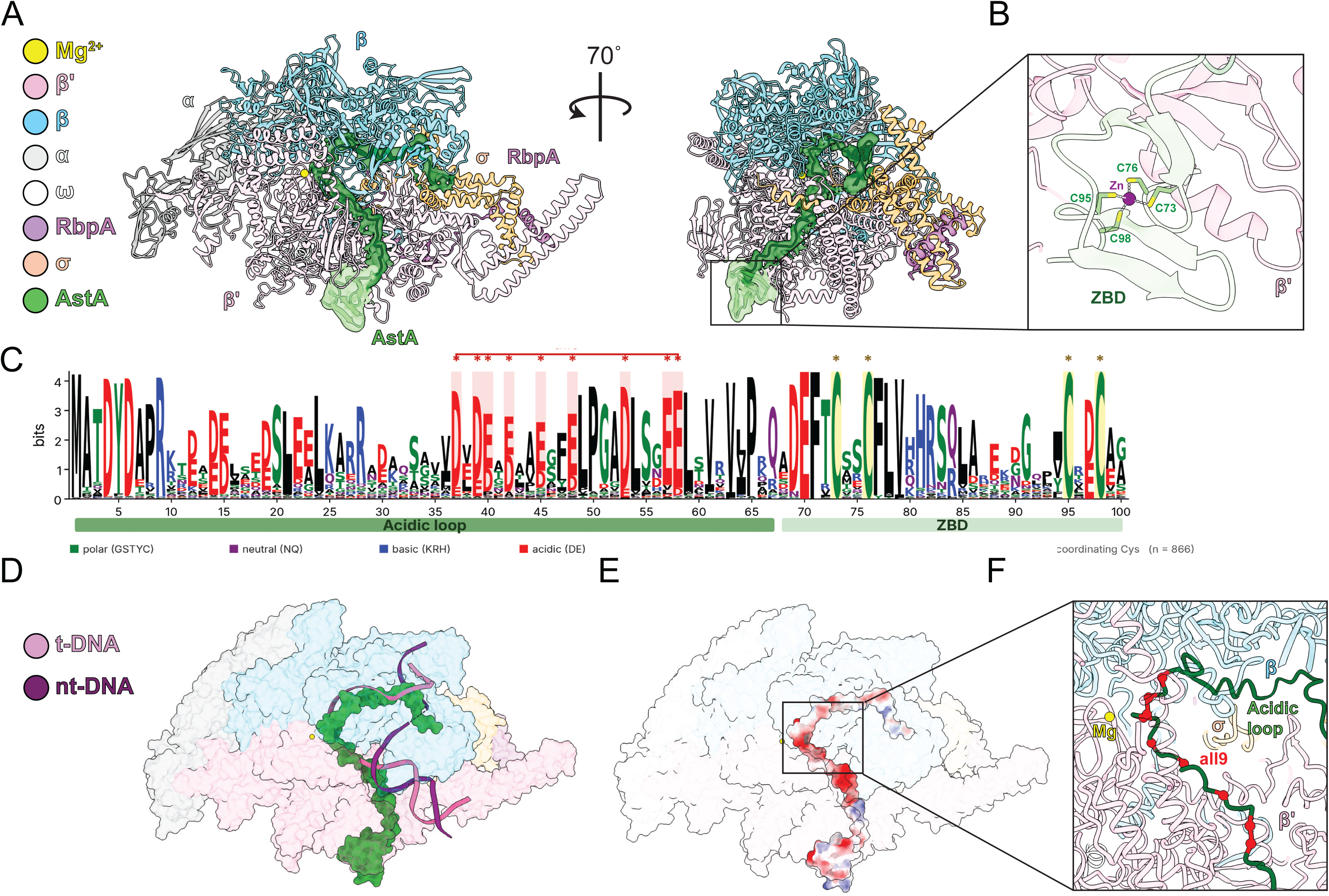
Structure of the AstA-RNAP complex reveals that AstA is a DNA mimic. **A.** Cryo-EM structure of AstA bound to *M. tuberculosis* RNAP-holo (see maps in Figures S2, S3 and S4). AstA contains an N-terminal acidic loop (dark green) and a C-terminal Zinc-Binding Domain (ZBD, light green). The subunits of RNAP and active site magnesium are colored according to the legend. **B.** Zoomed-in view of the AstA ZBD, showing the Zn^2+^-ion coordinated by four cysteines (C73, C76, C95, C98). **C.** Sequence conservation across the AstA family. WebLogo ^48^ of 866 actinobacterial AstA homologs, trimmed to the columns present in *M. tuberculosis* AstA so that positions are numbered as in Rv2699c (Supplementary Data Files 3 and 4). Letter height indicates sequence conservation in bits. Residues are colored by chemistry: polar (G, S, T, Y, C) green, neutral (N, Q) purple, basic (K, R, H) blue, acidic (D, E) red, hydrophobic black. The acidic loop and zinc-binding domain (ZBD) are indicated below the logo. The nine acidic residues mutated collectively (all9) are marked with red asterisks and shaded, and each is acidic in 85–99% of family members; the four cysteines of the ZBD are highlighted in yellow with gold asterisks. **D.** The AstA acidic loop is a DNA mimic, occupying the path of the template DNA (t-DNA, light pink ribbon) within the transcription bubble. The nt-DNA is shown as a purple ribbon. **E.** Surface electrostatic potential of the RNAP-holo/AstA complex reveals strong negative (red color) charge along the AstA-occupied DNA path. **F.** Positions of acidic-loop residues (red) that contribute to AstA negative charge occupying the DNA channel. and were mutated for functional analysis; residue identities are indicated by red asterisks in (C).

The structure revealed that AstA comprises two structural elements: an N-terminal acidic loop and a C-terminal globular domain formed by two pairs of antiparallel β-strands scaffolded by a Zn^2+^-ion coordinated by four cysteines (C73, C76, C95, C98), which we term the Zinc-Binding Domain (ZBD) (Figure 2A–C). Sequence alignment across AstA orthologs showed that the acidic loop and the four ZBD cysteines are highly conserved (Figure 2C). AstA engages RNAP through a bipartite interaction. The ZBD binds a cleft between the shelf and jaw domains, anchoring AstA to the surface of RNAP near the entrance to the RNAP active site cleft, while the acidic loop threads through the active site cleft of the enzyme (Figure 2A-F). The path of the AstA N-terminal loop through the RNAP active site cleft nearly exactly superimposes on the template-strand (t-strand) DNA of a transcription elongation complex^29^.

Thus, productive template DNA binding and AstA binding are mutually exclusive (Figure 2D). We also noted that the N-terminal loop sequence is enriched in acidic residues, mimicking the negative charge of the DNA phosphate backbone. Electrostatic surface analysis of AstA confirmed that the N-terminal loop not only follows the path of t-strand DNA through the RNAP active site cleft, but is electronegative across its surface, consistent with a model of DNA mimicry (Figure 2E, F). We note that the conserved acidic residues are located in close proximity to the downstream end of the transcription bubble, close to the RNAP active site (Figure 2F). The rest of the loop overlaps with the upstream DNA fork.

### AstA bipartite interaction with RNAP is required for viability and nucleoid localization

To test if both the ZBD and DNA mimic loops are required for AstA essential function, we employed the allele switching assay in Figure S1A using MSm-AstA alleles with mutations in the ZBD (AstA-C73A/C76A; predicted to disrupt the tertiary structure of AstA-ZBD) or AstA lacking the N-terminal acidic loop that occupies the DNA channel (AstA 61-100; Figure 2C). We observed that both the ZBD and the acidic tail were required for the essential function of AstA (Figure 3A). To test if the negative charge of the loop was critical, we mutated all nine conserved acidic residues in the acidic tail (D>N or E>Q; termed all9, see Figure 2C). The all9 allele was very inefficient at supporting *M. smegmatis* viability (Figure 3A), but we did isolate rare surviving *M. smegmatis* with AstA-All9, which grew slowly. Therefore, both AstA ZBD and acidic loop are critical for AstA function and essentiality.

**Figure 3.**
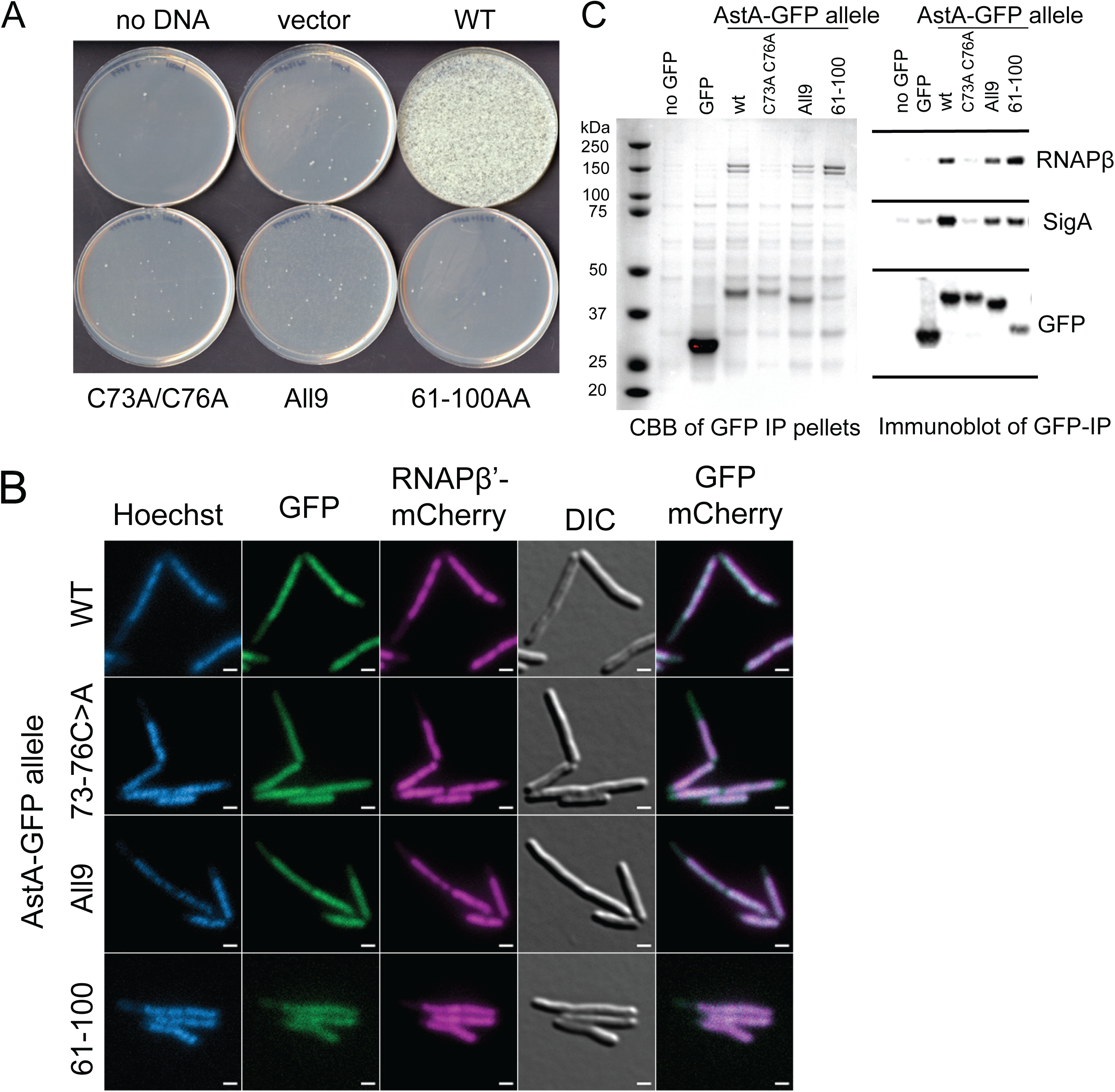
Differential domain requirements for AstA RNAP binding and essential function. **A.** Both the ZBD and acidic tail are required for the essential function of AstA. Allele swaps in *M. smegmatis* carrying the only copy of AstA at the L5 *attB* site transformed with no DNA, vector, or plasmids encoding WT AstA-GFP, AstA(C73A C76A)-GFP, AstA(D37N, D39N, E40Q, E42Q, E45Q, E48Q, D53N, E57Q, E58Q)-GFP (All 9), or AstA (61-100AA)-GFP demonstrating that both the zinc binding domain and the acidic loop are required for optimal viability. **B.** ZBD is necessary and sufficient for RNAP colocalization. Live cell fluorescence microscopy of Hoechst-stained *M. smegmatis* expressing an mCherry fusion to RNAP β’ and GFP fusions to the indicated alleles of AstA expressed as a second copy with endogenous AstA. **C.** AstA zinc binding domain, but not the acidic tail, are required for RNAP interaction *in vivo*. Coomassie stained (CBB) gel of NB-GFP precipitated eluates from DSP-crosslinked lysates made from the *M. smegmatis* strains in panel B expressing the indicated GFP tagged alleles of AstA (or unfused GFP) Right: Immunoblot of NB-GFP precipitated eluates probed with anti-RNAPβ (top), anti-SigA (middle), or anti-GFP (bottom). All alleles of AstA are efficiently precipitated, but mutations in the ZBD abolish the RNAP interaction, whereas deletion of the acidic tail, while not supporting viability, still interacts with RNAP.

Fluorescence microscopy of *M. smegmatis* expressing AstA variants fused to GFP (as second copies due to their inability to support viability) revealed that both acidic tail truncation and acidic tail mutations still colocalized with RNAP on the nucleoid (Figure 3B), but mutation of the ZBD abolished RNAP colocalization and the associated GFP signal was diffuse in the cytoplasm.

To investigate the structural requirements for biochemical association of AstA with RNAP *in vivo*, we immunoprecipitated AstA-GFP alleles from the *M. smegmatis* strains in Figure 3A-C using an anti-GFP nanobody. All AstA mutant proteins were detected, and both acidic tail mutations (truncation and All9) copurified with RNAP, as detected by immunoblot for RNAPβ or SigA (Figure 3C). In contrast, AstA with the ZBD mutation (C73A/C76A) did not coprecipitate with RNAP, confirming that the zinc binding domain is required for RNAP interaction. Taken together, these results demonstrate that both the surface-binding ZBD and the DNA-mimic acidic tail are required for the essential function of AstA, but that only the ZBD is required for RNAP binding.

### Promoter DNA outcompetes AstA for binding to RNAP-holo

The cryo-EM structures of AstA bound to RNAP-core and RNAP-holo revealed that AstA binds each form of the enzyme similarly. To determine the relative binding preference of RNAP-holo for AstA versus promoter DNA, we performed competition-binding experiments monitored by native mass spectrometry (nativeMS), which resolves distinct noncovalent RNAP-bound complexes within a single mass spectrum (Figure 4A). Mixtures of *M. tuberculosis* RNAP-holo with MTb-AstA or AP3 promoter DNA allowed detection of the predicted complexes (Figure 4A, bottom and middle panels). Addition of promoter DNA (*AP3*) to the RNAP-holo/AstA complex resulted in complete displacement of AstA and formation of promoter-bound RNAP complexes, with no RNAP-holo/DNA/AstA ternary complex observed (Figure 4A, top-left panel). Each observed complex matched its expected mass (deviations of 0.01–0.12% from expected; see Methods), calculated from component masses, confirming the assigned stoichiometries. This indicates that promoter DNA effectively outcompetes AstA for RNAP-holo binding, consistent with DNA insertion into the active site channel displacing the AstA acidic loop and reducing AstA’s affinity for RNAP. We note that because native MS captures complexes under non-equilibrium, gas-phase conditions, we cannot rule out that a transient or lower-affinity ternary complex forms in solution but is not captured by this method.

**Figure 4.**
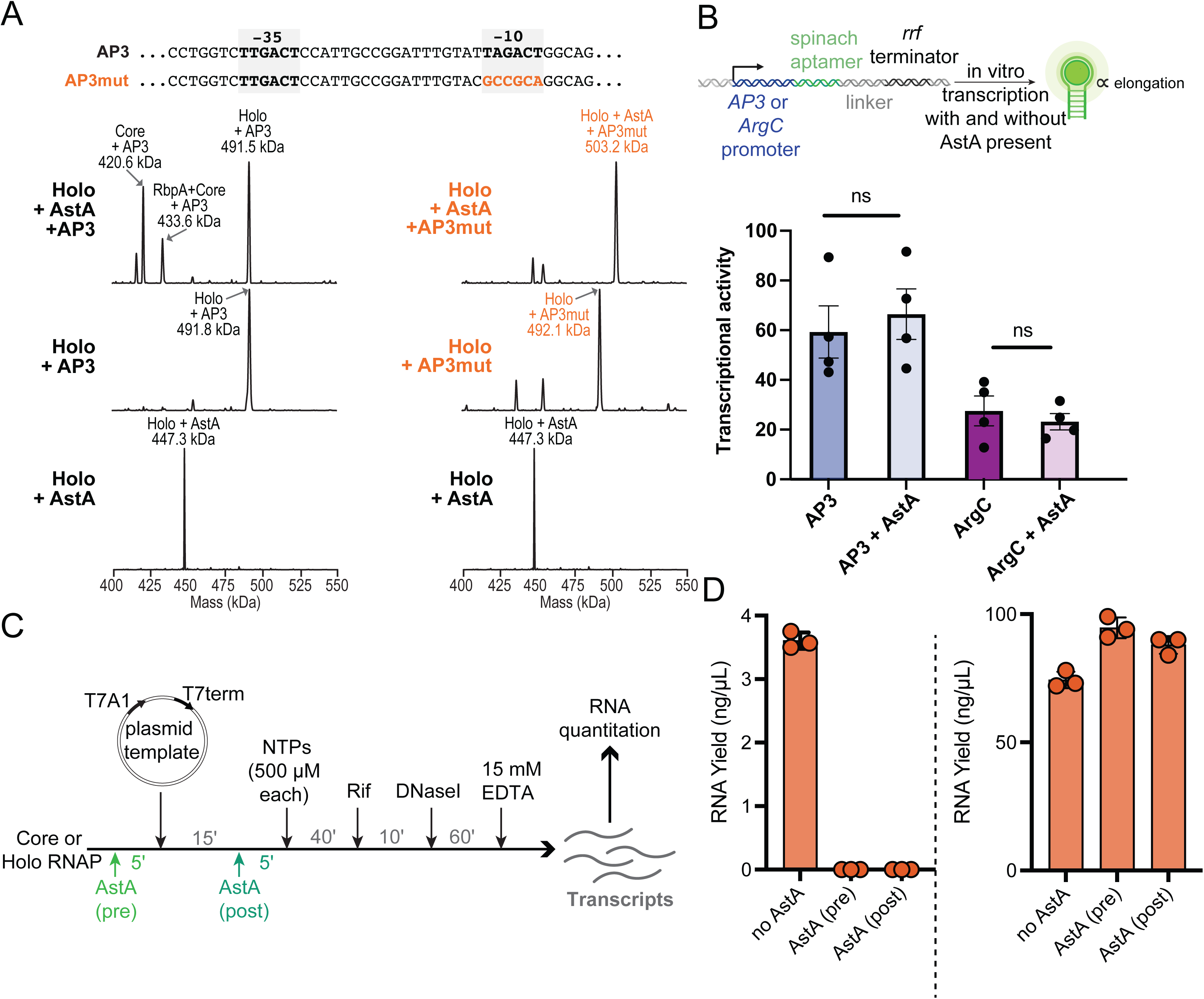
AstA competes with promoter DNA for binding to RNAP-core and selectively suppresses nonspecific transcription by RNAP-core. **A.** Promoter DNA displaces AstA from RNAP-holo, and this displacement requires insertion of the −10 promoter element into the RNAP active-site channel. RNAP-holo and AstA (1 µM) were mixed and incubated for 5 min at room temperature prior to native-MS analysis (lower panels). WT *AP3* (left) or a −10-scrambled mutant (*AP3mut*, right) dsDNA (1 µM, 1:1 molar ratio) was then added to RNAP-holo alone (middle panels) or to the preformed RNAP-holo/AstA complex (top panels). Observed complex masses are labeled on each spectrum. Scrambling the −10 element permits formation of a ternary RNAP-holo/AstA/DNA complex (top right), which is absent with WT promoter DNA (top left). **B.** Top, schematic of the fluorescence-based aptamer transcription assay used to measure RNAP-holo transcriptional activity from the *AP3* or *argC* promoter in the presence or absence of AstA. Bottom, AstA has no significant effect on transcriptional activity (measured at spinach aptamer fluorescence) from either promoter (ns, not significant; n = 4 independent replicates; mean ± SEM). **C.** Schematic of the *in vitro* transcription assay. *M. tuberculosis* RNAP-core or -holo, with or without AstA (added before [pre] or after [post] template DNA), was incubated with negatively supercoiled plasmid DNA in the presence of NTPs prior to RNA purification and quantification. The T7A1 promoter is a strong *E. coli* promoter recognized by *M. tuberculosis* RNAP-holo to initiate transcription^49^. **D.** RNA yield from *in vitro* transcription reactions with RNAP-core (left) or RNAP-holo (right), with no AstA or with AstA added pre- or post-plasmid DNA. AstA abolishes transcription by RNAP-core but has no effect on RNAP-holo (mean ± SD, n = 3).

Bacterial RNAP-holo binds promoter DNA via two core motifs: the upstream −35 element and the downstream −10 element. Binding initiates with RNAP-holo engaging the double-stranded −35 element via interactions with the housekeeping σ factor (Figure 4A); the −10 element is then unwound and inserted into the main channel^2,31,32^. We therefore reasoned that mutating the −10 element while preserving the −35 element would allow RNAP to bind promoter DNA, but prevent downstream DNA from being inserted into the main channel. This design may allow a stable ternary complex of AstA, RNAP-holo, and promoter DNA to form, since the AstA acidic loop would occupy the main channel and stabilize AstA binding to RNAP-holo while remaining compatible with DNA binding on the −35 element, because the mutated −10 element would no longer displace the acidic loop. Indeed, mutation of the −10 element still permitted DNA association with the AstA-bound RNAP-holo but failed to displace AstA (Figure 4A, top right panel). The native-MS of RNAP-holo/AstA with AP3mut revealed a new, higher-mass species at 503.2 kDa, consistent with the mass of the predicted ternary complex (502,564 Da).

This confirms that insertion of the −10 element of the promoter into the RNAP active site cleft drives AstA displacement. Together, these results indicate that AstA occupies the RNAP DNA-binding channel to restrict nonspecific DNA engagement, while being readily displaced upon binding of promoter DNA that can fully engage both the −35 and −10 elements. The data also suggest that AstA would prevent DNA without -10 elements from being transcribed by RNAP-holo.

### AstA selectively inhibits σ-independent, non-specific transcription

To test the effect of AstA on transcription by *M. tuberculosis* RNAP-holo, we performed transcription assays using a fluorescence-based aptamer assay to measure promoter-specific transcriptional activity (Figure 4B)^33,34^. Consistent with the native MS data, AstA did not affect RNAP-holo transcription from either promoter tested (*AP3* and *argC*), suggesting that although AstA can bind RNAP-holo and occupy the DNA channel, it does not inhibit sigma-initiated transcription at bona fide promoters by RNAP. We next investigated the effect of AstA on non-specific transcription by RNAP-core. Recent work has shown that *E. coli* RNAP can engage in spurious, σ-independent nonspecific transcription, and that the resulting transcripts are prone to R-loop formation^8^. To first establish whether *M. tuberculosis* RNAP is similarly capable of σ-independent transcription, we performed *in vitro* transcription assays on negatively supercoiled plasmid DNA using *M. tuberculosis* RNAP-core or RNAP-holo (Figure 4C). As with *E. coli* RNAP, *M. tuberculosis* RNAP-holo produced RNA, whereas *M. tuberculosis* RNAP-core generated substantially lower yields of RNA (Figure 4D), consistent with σ-independent, nonspecific transcription initiation by *M. tuberculosis* RNAP-core.

We then asked whether AstA selectively inhibits σ-independent transcription while preserving σ-dependent, promoter-directed transcription on negatively supercoiled DNA (as observed for linear DNA in Figure 4B). *In vitro* transcription in the presence of AstA, added either before (pre) or after (post) DNA template, had no noticeable effect on *M. tuberculosis* RNAP-holo activity (Figure 4D). By contrast, AstA (added either before or after template addition) completely abrogated RNA production by Mtb RNAP-core (Figure 4D). AstA thus discriminates between promoter-directed and promoter-independent modes of RNAP transcription, selectively preventing nonspecific transcription by *M. tuberculosis* RNAP-core.

Because nonspecific transcription by *E. coli* RNAP-core is prone to forming extended RNA:DNA hybrids, or R-loops, we asked whether transcripts produced by *M. tuberculosis* RNAP-core were similarly present as RNA:DNA hybrids. To test this, we repeated the *in vitro* transcription assay with *M. tuberculosis* RNAP-core, omitting the DNaseI treatment step. We then treated half of each reaction with RNase H and left the other half untreated, followed by dot blotting onto a positively charged membrane and detection with S9.6, an antibody specific for RNA:DNA hybrids ^35^ (Figure S5). Consistent with its inhibitory effect on nonspecific transcription, AstA reduced the accumulation of transcription-associated R-loops, as measured by S9.6 signal (Figure S5A,B). These results demonstrate that AstA suppresses σ-independent, nonspecific transcription by RNAP-core and, by extension, prevents the formation of transcription-associated R-loops *in vitro*.

### AstA suppresses nonspecific transcription *in vivo*

The effect of AstA on transcription in vitro suggests that it may suppress nonspecific transcription by RNAP-core by preventing DNA binding, but that σ^A^-directed transcription is unaffected. To determine the effects of AstA on transcription *in vivo*, we conditionally depleted AstA in *M. bo*vis BCG via inducible CRISPRi knockdown^36^. We collected RNA after 68 hours of AstA depletion, a time point at which cells remain viable, but AstA protein is lost (Figure S1C). We analyzed stranded RNA sequencing for AstA dependent transcriptional effects in parallel with Cappable-seq ^37,38^ to determine changes in transcriptional start site (TSS) utilization. Loss of AstA caused genome wide spurious transcription in both the sense and antisense directions (relative to annotated genes) with no apparent chromosomal positional preference (Figure 5A, Table S4). Some of the most dramatically upregulated transcripts detected by RNA sequencing were antisense transcripts in proximity to promoters of differing architecture, including at the 3’ end of *BCG_0004*, upstream of codirectionally transcribed DNA gyrase, the 3’ end of *BCG_0247*, upstream of *pckA*, and an antisense transcript at the 5’ end of *BCG_0624c* in a divergent promoter pair (Figure 5A-C, Table S5). To determine if these AstA suppressed transcripts result from new RNAP initiation events, we analyzed Cappable-seq data from the same experiment by TSSpredator^38^ to detect and classify new TSS utilization (Table S5). We detected bidirectional alterations in TSS usage on the sense strand (Figure5B, inner ring), but a clear enhancement of new or enhanced TSSs in the antisense direction (Figure 5B, outer ring). Among the TSSs that changed with AstA depletion, antisense TSS upregulation was strongly enhanced, whereas sense TSS change was equally balanced between up and downregulation (antisense TSS: 271up/107 down vs sense TSS: 303up/257down; Fisher exact OR 2.15, p=6.2×10^−8^). Limiting the analysis to TSSs that appear in only one condition (i.e. gain/loss of a TSS), appearance of a new antisense TSS was much more likely than loss of an antisense TSS (67 gained vs 37 lost) whereas sense TSS gain/loss was balanced (89 gained/94 lost). Primary TSSs of annotated genes were suppressed somewhat by AstA depletion, confirming that AstA does not inhibit sigma directed transcription *in vivo* (primary TSS up/down=78/104, odds ratio compared to antisense TSSs 3.38, p=8.3×10^−11^ ,Table S5). To confirm these findings, we constructed nanoluc reporters containing the upstream sequences of several upregulated antisense transcripts and tested their expression with AstA depletion. Depletion of AstA did not affect reporter activity from an empty reporter, a reporter containing a synthetic terminator, or an unregulated locus from the Cappable seq (*BCG_0378*), but did significantly increase the antisense transcripts of *BCG_0004*, *BCG_0247*, and *BCG_0745* (Figure 5D).

**Figure 5:**
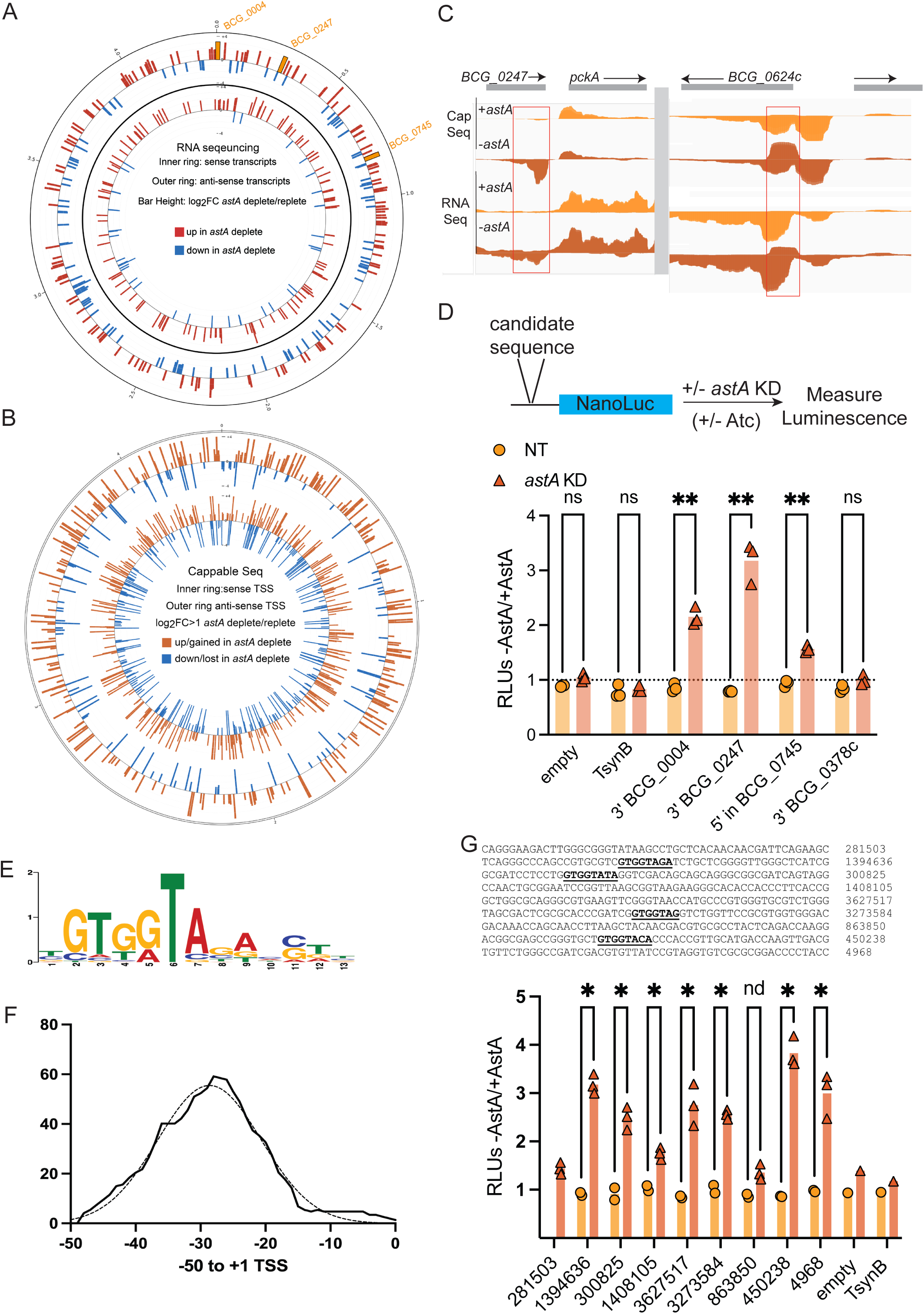
AstA suppresses cryptic spurious transcription initiation *in vivo*. **A.** Compiled results of RNA sequencing performed on triplicate cultures of *M. bovis* BCG with or without depletion of AstA with CRISPRi (see methods). The circle plot of the BCG Pasteur genome depicts sense transcripts (in the same direction as the annotated coding element, inner ring), or antisense transcripts (in the opposite direction as the annotated coding element, outer ring) with the bar height indicating log_2_FC (plotted values are log_2_3, p<0.01 as a cutoff) of AstA depletion/AstA replete and the color indicating whether the transcript is enhanced (red) or lost (blue) with AstA depletion. Three antisense loci strongly induced by AstA depletion are labeled in gold. **B. AstA suppresses cryptic antisense transcription initiation**. Compiled results of Cappable-seq to map transcription start site utilization in cells lacking AstA. RNA from the experiment in (A) was analyzed by capable seq^37^ and TSSpredator^38^ and TSS sites significantly changed with AstA depletion were mapped to the BCG genome. The inner ring depicts sense TSSs and the outer rings depicts antisense TSSs with the gold indicating TSSs enhanced by AstA depletion and blue TSSs lost in AstA depletion. **C.** Cappable-seq (Cap-Seq) and RNA sequencing reads from the experiments in A,B depicting the antisense transcripts at *BCG_0247* and *BCG_0624c* in *astA* depleted cells highlighted in red boxes. **D.** Schematic of a nanoluc reporter construct with candidate cryptic promoter sequences identified in RNA and C-seq. Candidate reporters are assayed in *M. smegmatis* with and without *astA* depletion. Bar graph depicts the luminescence ratio of -AstA/+AstA cells with each point representing a biologic replicate and error bars are SD. Statistical significance was determined by unpaired t-test with ** indicating p<0.001. **E.** DNA sequence motif detected by STREME analysis of the 50BP upstream of the 419 antisense TSSs detected by Cappable-seq in AstA depleted cells. This motif is present in 134 of 419 (32%) TSS sites. **F.** Distribution of the position of the motif shown in (E) in relation to the TSS. The y axis is percent of sequences that span that position and the X axis is the 50NT upstream of the TSS. The solid line plots the observed frequencies of each position from 147 TSSs with the motif in (E) (this number differs from 134 due to multiple sequence versions of the motif present at some locations) and the dotted line a nonlinear fit curve of that data. **G.** 9 candidate 50BP upstream sequences (labeled by position in the BCG chromosome) that drive antisense cryptic transcription in the absence of AstA, including 4 with the motif in (E), (underlined), were assayed by Nanoluc reporter assay. Bar graph depicts the luminescence ratio of -AstA/+AstA cells with each point representing a biologic replicate (n=3) and error bars are SD. Statistical significance was determined by unpaired t-test with * indicating p<0.01. Numbers represent genome positions.

The appearance of new antisense transcription start sites suggests that AstA suppresses nonspecific initiation, consistent with its in vitro biochemical activity. To determine if these new TSSs are initiating from a common sequence, we analyzed the DNA sequences 50 bp upstream of 419 antisense TSSs upregulated by >2 fold with AstA depletion using MEME/STREME^39^. We identified a motif present in 134 of 419 analyzed sequences with the core motif 5’-GTGGTA-3’ with more variability at the 3’ end (Figure 5E). The average spacing of this motif from the TSS was ∼28NT (Figure 5F), placing it in the spacer region of classical bacterial promoters containing a -10 and -35 and consistent with our finding that AstA does not inhibit holoenzyme transcription of promoters with a -10 element. To determine if this motif, and other sequences upstream of the AstA suppressed TSSs, could direct cryptic transcription when AstA is missing, we constructed nanoluc reporters each containing 50nt upstream of TSSs, 4 of which contained the most commonly detected motif (Figure 5G). No tested sequence drove transcription in wildtype (WT) cells, but all 4 motif-containing sequences and 3 other sequences suppressed by AstA (but without a conserved motif) strongly drove transcription when AstA was depleted, confirming that AstA suppresses cryptic transcription at specific chromosomal sequences. To confirm that the most frequently detected motif (GTGGTACA) was required for AstA suppression of transcription, we introduced mutations into the 5’ GTGG or the 3’ TA and observed that any perturbation of this sequence abolished the effect of AstA depletion on reporter activity (Figure S6A,B).

### AstA guards against RNAP-core activation of topologically sensitive cryptic promoters

The effect of AstA on transcription by RNAP-core, but not RNAP-holo, suggests that AstA may guard against inappropriate initiation by free RNAP-core (unassociated with σ). To test this idea *in vivo*, we constructed an inducible overexpression system for all components of core polymerase (β, β’,α, ω) and coupled this with inducible knockdown of AstA1 and AstA2 in *M. smegmatis*. Overexpression of RNAP-core in WT cells transiently delayed cell growth, but this effect was enhanced when AstA was depleted such that excess RNAP-core arrested cell growth (Figure 6A). For AstA-suppressed spurious transcription from the motif in Figure 5E, overexpression (OE) of RNAP-core in WT cells minimally affected expression, but core overexpression coupled with AstA loss dramatically drove transcription above AstA loss alone (Figure 6B).

**Figure 6:**
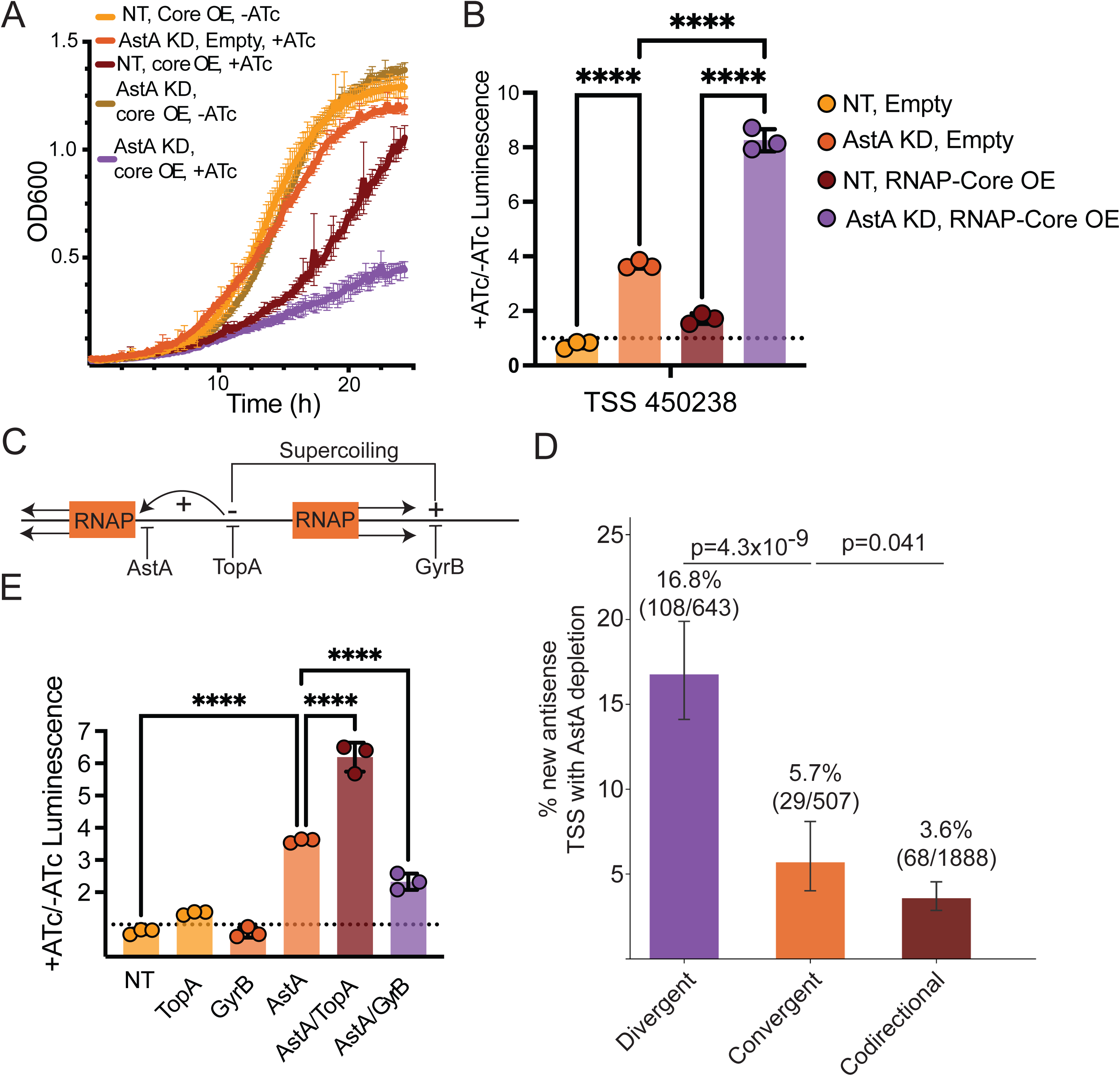
AstA suppresses cryptic transcription by RNAP core at supercoiling sensitive sites. **A.** Growth curve of *M. smegmatis* with or without AstA depletion (KD) and with or without overexpression (OE) of the four components of core RNAP (α, β, β’, ω). Both AstA KD and core OE are ATc inducible. **B.** Nanoluc reporter assay of TSS 450238 (see Fig 5G) in *M. smegmatis* WT with nontargeting (NT) CRISPRI, AstA1/2 knockdown, NT+ core RNAP overexpression, or AstA1/2 KD+ core RNAP overexpression. Each point represents a biological replicate (n=3) and error bars are SD. **C.** Model of supercoiling dynamics around transcribing RNAP (direction indicated by the double arrow). Positive supercoils are generated in front of transcribing RNAP, whereas negative supercoils are generated behind. DNA gyrase counteracts positive supercoiling by relaxing DNA in front of RNAP and topoisomerase (TopA) counteracts excessive relaxation behind RNAP. A subset of AstA suppressed cryptic promoters occur in regions of negative supercoiling behind RNAP (D). **D.** Antisense TSSs suppressed by AstA occur more frequently in divergent promoter intergenic regions. The Y axis plots the percentage of each intergenic type with a new TSSs (defined as TSS predator step height in AstA deplete/replete>2) in an intergenic window extended 100bp into each neighboring gene and the statistical test between intergenic types is by the fisher exact test and the error bars are 95% CI of each proportion. **E.** Nanoluc reporter assay of the cryptic promoter 5’ of the *pckA* promoter (labeled 3’ BCG_0247 in figure 5C,D) in *M. smegmatis* with nontargeting CRISPRi knockdown guides, guides targeting TopA, GyrB, AstA, or dual guides targeting AstA/TopA, or AstA/GyrB. In the AstA knockdown background, TopA depletion further increased antisense transcription, whereas GyrB depletion reduced it, consistent with their opposing effects on supercoiling (see C). In all panels, statistical significance was determined by ANOVA with corrections for multiple comparisons. ** adjusted p<0.01, *** adjusted p<0.001, **** adjusted p<0.0001.

We hypothesized that the cryptic transcription suppressed by AstA might be sensitive to torsional stress in localized areas of chromosomal topology. Transcribing RNAP creates downstream positive supercoiling and upstream negative supercoiling^40^ (Figure 6C). In some AstA-sensitive cryptic promoters, transcription initiates in the opposite direction to promoters (Figure 5C) and the conserved cryptic promoter motifs are AT rich (Figure 5E), suggesting that they may be sensitive to negative supercoiling, which would lead to easier unwinding of the DNA duplex, a prerequisite for transcription initiation by RNAP-core or RNAP-holo^8^. Divergent cryptic promoters, exemplified by *BCG_0624c* (Figure 5C), would be particularly susceptible because negative supercoiling between two divergent promoters would accumulate in the intergenic region. We analyzed Cappable-seq data by quantifying the frequency of AstA-suppressed cryptic promoters according to the architecture of the promoters flanking each intergenic region. AstA suppressed loci were significantly enriched at divergent promoters compared to either convergent or codirectional promoters (Figure 6D). To test this hypothesis, we used the AstA sensitive reporter system and partially depleted DNA gyrase (which relieves positive supercoiling downstream of RNAP) or TopA, which relieves negative supercoiling upstream of RNAP (Figure 6C).

Depletion of Gyrase or TopA did not stimulate transcription from cryptic promoter sites in AstA sufficient cells (Figure 6E, S7). However, depletion of TopA, which exacerbates negative supercoiling, strongly enhanced the cryptic transcription in AstA deficient cells, consistent with AstA suppressing spurious initiation at sites susceptible to melting (Figure 6E,S7). Consistent with this model, depletion of Gyrase had the opposite effect and suppressed cryptic transcription with AstA loss (Figure 6E, S7).

## Discussion

From the earliest discovery of RNAP as the agent of RNA synthesis on a DNA template, a central paradox has existed: how is the specificity of gene expression controlled? In bacteria, promoter specific binding by σ factors as part of the RNAP-holo is one solution to this paradox, but how the intrinsic nonspecific RNA synthesis activity of RNAP-core is restrained, or whether it needs to be restrained, has been unknown. The subsequent structure of RNAP from all three domains revealed the DNA binding channel is highly charged, suggesting that factors must be in place to prevent nucleic acids from binding free RNAP-core (Fig. 7A). Our data identify a new mechanism of transcriptional quality control that acts on RNAP-core to suppress the intrinsic nonspecific ability of RNAP to synthesize RNA on DNA, particularly on negatively-supercoiled templates. AstA is a previously unrecognized component of the transcription cycle that is essential for viability and competes with DNA for binding to RNAP-core through an acidic tail that mimics DNA (Figure 2D). We show that loss of AstA *in vivo* results in chromosome wide nonspecific transcription that initiates outside of recognized σ-dependent promoters, in many cases antisense and divergent from transcription units, leading to cell death. We demonstrate that one function of AstA is to suppress nonspecific transcription in regions of negative supercoiling behind RNAP in between divergent promoters *in vivo* and on supercoiled plasmid *in vitro*. AstA therefore defines a new mechanism of transcriptional specificity working in parallel to sequence specific transcription factors acting at initiation. Importantly, most work on transcriptional specificity in bacteria has focused on factors, like Rho, that terminate spurious transcription or degrade nonspecific transcripts, both mechanisms that act post-initiation. AstA acts at the earliest stage of the transcription cycle (Figure 7B) binding to RNAP-core and inhibiting DNA binding, thereby suppressing nonspecific transcription before it can begin. AstA thus exemplifies a newly discovered checkpoint of transcriptional specificity acting at initiation, competing with sequence specific transcriptional initiation.

**Figure 7:**
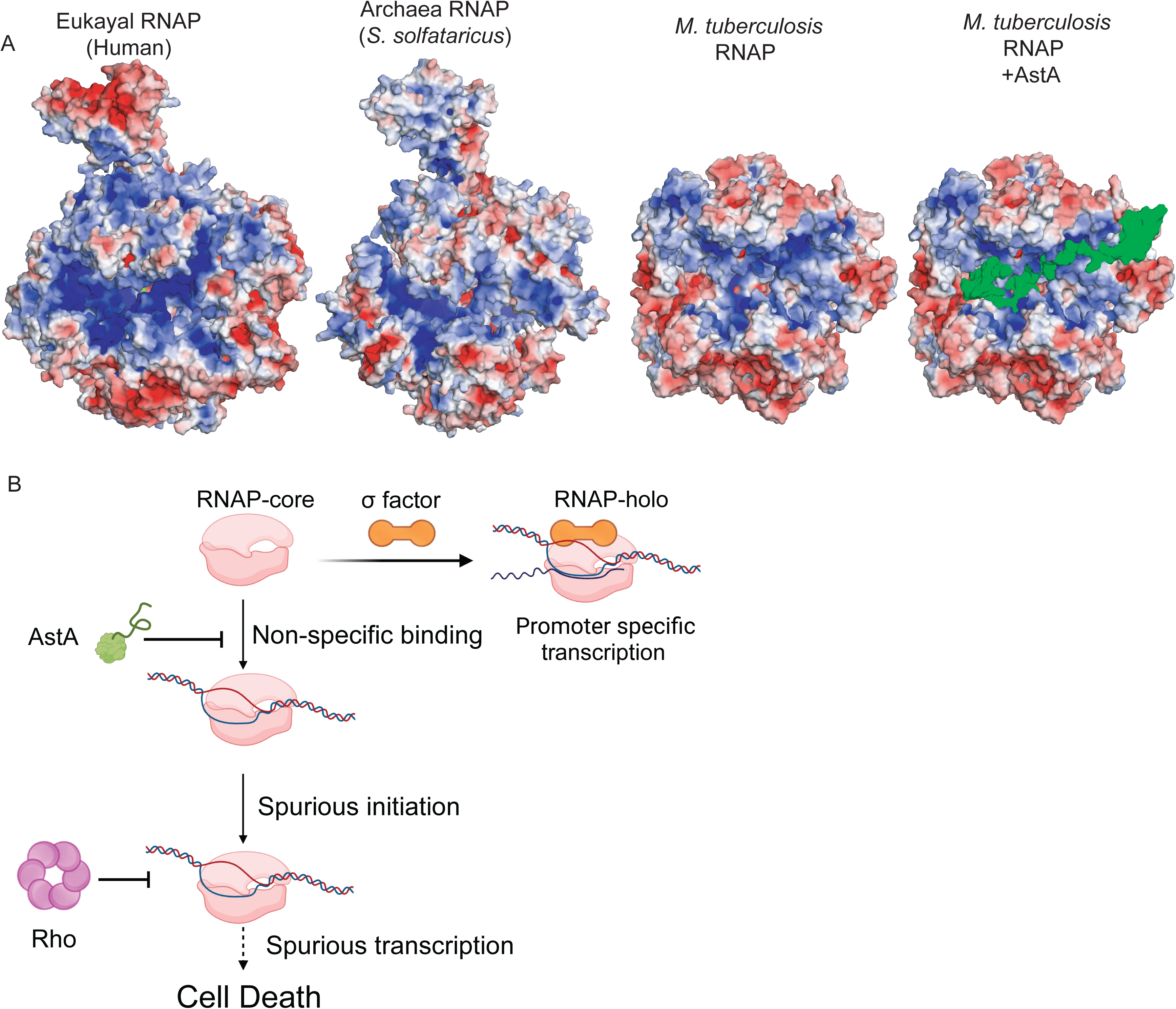
Model for AstA as a gatekeeper against spurious transcription. **A.** RNAPs across the three domains of life have highly positively charged clefts. Electrostatic rendering. Eukarya RNAP II (human): PDB 9EHZ^50^, Archaea RNAP(*Sulfolobus solfataricus*): PDB 2PMZ^51^ and Prokarya RNAP (*M. tuberculosis*): This study. Electrostatic potentials were calculated with APBS^52^ in PyMOL Schrödinger, LLC (The PyMOL Molecular Graphics System, Version 3.1.5.1). The last panel demonstrates how AstA guards the positively charged cleft. **B.** RNAP-core, pink, has two possible fates: Association with a σ factor (orange) to form the holoenzyme (RNAP-holo), which recognizes promoters for promoter-specific transcription. The second fate is that RNAP-core can bind DNA non-specifically, leading to spurious initiation and the production of spurious transcripts, which is ultimately lethal. AstA (green) blocks the non-specific engagement of RNAP-core with DNA, acting at an early step of this pathway. Rho (magenta) acts later, terminating transcripts that have already been spuriously initiated^14–16^.

Our study raises multiple questions that prompt further studies. Although AstA paralogs are present in Actinobacteria and absent from other phyla, it is possible that similar mechanisms may exist to suppress nonspecific transcription by RNAP-core in other bacteria. New protein modeling techniques that can screen proteomes hold promise for discovering new RNAP binding proteins that could be characterized for AstA-like function^41^. The conserved sequence motif we detected as driving a subset of AstA regulated nonspecific transcripts is AT rich, particularly at the 3’ end, and it is possible that this AT rich motif, in a highly GC rich genome, represents a special susceptibility point of supercoiling sensitivity, such that AstA function is required ^42^. It has been observed that H-NS in *E. coli* plays a similar role in suppressing spurious transcription at AT rich regions^43,44^ and we note that H-NS is absent in mycobacteria. Loss of AstA is accompanied by pervasive nonspecific transcription, much of it antisense, which can have pleiotropic effects ranging from inhibition of gene expression of specific loci, global genome instability via R loop formation, inhibition of DNA replication due to excessive RNAP arrays on the chromosome, inhibition of translation, and diversion of RNAP away from specific gene expression^45–47^. Further work will be required to dissect the mechanisms of cell death during pervasive nonspecific transcription. An additional question about AstA function is its mechanism of regulation and dynamic competition between AstA-RNAP-Core and AstA-RNAP-Holo. Our data demonstrate that AstA competes with DNA through a DNA mimic tail that closely follows the path of the template strand DNA in the RNAP complex. This DNA mimic tail can be displaced by promoter DNA and RNAP-holo, but AstA can still bind RNAP through the C terminal ZBD. Our nativeMS also shows that AstA can also bind RNAP-holo bound to DNA with a -35 element but missing a canonical -10, suggesting it could also function to prevent non-specific initiation by RNAP-holo at promoters without a canonical -10 element. Further work will be required to determine how the AstA acidic loop is controlled. Is the displacement of AstA from the DNA channel a function of the relative affinity of sigma for its promoter binding site, therefore competing with the AstA tail? Alternatively, is the dissociation of the tail from the template strand channel regulated in some way such that the cell can tune the level of nonspecific transcription in different conditions?

In summary, we have identified a new regulatory mechanism operating at the earliest stages of the bacterial transcription cycle during initiation. AstA is a new type of general transcription factor that dampens the nonspecific transcription activity of RNAP-core through dynamic competition with template DNA.

## Supporting information

Suplementary Data file 1: All 3,981 Actinomycetota reference proteomes retrieved from UniProt

Supplementary_Data_File_2_counts_by_taxon.tsv: Proteomes sampled and proteomes carrying PF13834, at three taxonomic ranks.

Supplementary_Data_File_3_alignment_n4541.fasta : 4,541 filtered DUF4193 family members

Supplementary_Data_File_4_logo_input_n866.fasta: the 866 sequences used to generate the sequence logo

## Acknowledgements

This work was supported by R35 GM118130 (S.A.D.), R35 GM151879 (E.A.C.), R01AI064693 (M.S.G), P30 AI168433 (Tri-I TRAC), the MSK Cancer Center support grant PO CA008748, a grant from the Kellen Women’s Entrepreneurship Fund and the Black Family Therapeutic Development Fund (E.A.C. and B.B.), and the Stavros Niarchos Foundation (SNF) as part of its grant to the SNF Institute for Global Infectious Disease Research at The Rockefeller University (P.D.B.O. and E.A.C.). E.B is supported by an NSF Graduate research fellowship. B.B. and M. K. were supported by the National Center for Advancing Translational Sciences, National Institutes of Health, through Rockefeller University, Grant # UL1 TR001866. F.J.T. is supported by a fellowship from the Simons Foundation (SFI-MPS-SFJ-00020432). We acknowledge the use of the Integrated Genomics Operation Core (RRID: SCR_027801), and the Proteomics Core facility (RRID SCR_027811) funded by the NCI Cancer Center Support Grant (CCSG, P30 CA008748). We thank Johanna Sotiris, Honkit Ng, and Mark Ebrahim of the Evelyn Gruss Lipper Cryo-EM Resource Center at the Rockefeller University for support with electron microscopy instrumentation and sample handling. The authors thank Laura Tuffery for help with proteomic sample processing. Some of the structural data were also collected at the Simons Electron Microscopy Center at the New York Structural Biology Center, with major support from the Simons Foundation (SF349247).

## Author Contributions

**Conceptualization** – AF, BB, EAC, MSG

**Methodology** – AF, BB, ML, PDBO, AT, YD, MK, SAD, EAC, MSG

**Validation** – AF, BB, ML, EAC, MSG

**Formal analysis** – AF, MSG, ZL,BB, YD, AT, PDBO, EAC

**Investigation** – AF, BB, ML, AT, FT, EB, RP, KA, MM, NM, PDBO, YD, MK

**Resources** – provision of materials, reagents, data

**Data curation** – AF, BB, PDBO, ML, EAC

**Writing – original draft** – AF, BB, EAC, MSG

**Writing – review & editing** – AF, BB, YD, AT, ML, SAD, EAC, MSG

**Visualization** – AF, BB, EAC, YD, MSG

**Supervision** – EAC, MSG

**Acquisition of funding** - SAD, EAC, MSG

Additional statement of contributions by co-first authors

Allison Fay performed all experimental work with live mycobacteria, including the data in Figures 1A-E, Figure 3, 5, 6, S1, S6, and S7

Barbara Bosch established the molecular framework underlying AstA’s function, including through genetic analyses and the biochemical and structural work shown in Figures 2, 4, S2, S3, and S4.

Mirjana Lilic supervised the biochemical and structural investigations, resolved and refined the structures, managed data curation and deposition of the structural repositories (PDB/EMDB), and contributed scientific oversight to the study.

---

**Figure S1.**
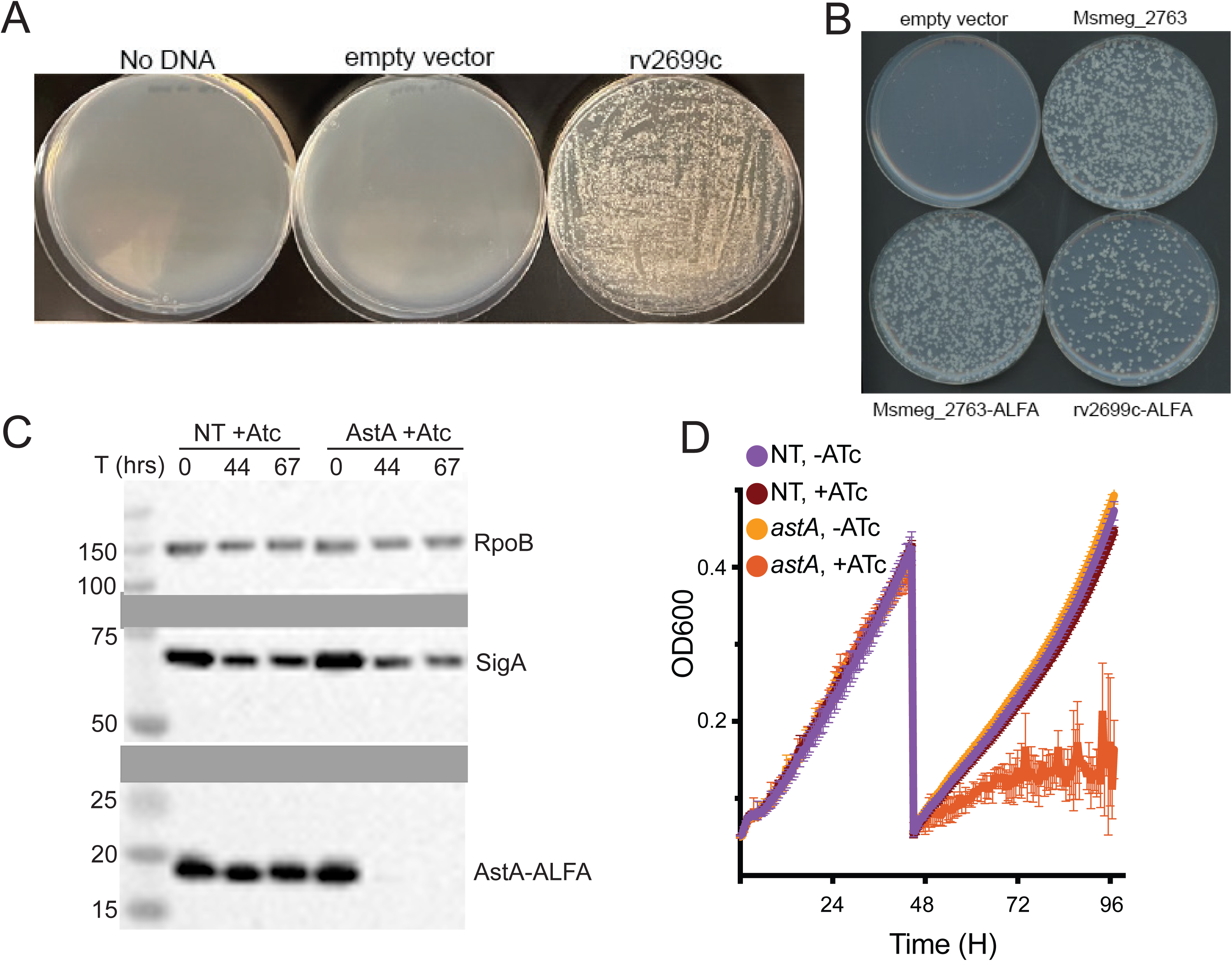
AstA is essential for mycobacterial viability. **A.** Allele swap to assess essentiality of *astA* (*BCG_2712c*) in BCG Pasteur. MGM7795 containing a deletion of *astA* and a second copy of *astA* at *attB*(L5) marked with a zeocin resistance cassette transformed with L5 integrating plasmids containing a streptomycin resistance cassette and encoding no gene (empty vector) or Mtb-AstA*-ALFA*. **B.** Allele swap to assess MS-AstA1 and MS-AstA2 redundancy *in M. smegmatis*. Double mutant strain MGM7768 containing deletions of both *astA* genes, *astA1* (*MSmeg_2763*) and *astA2* (*MSmeg_5328)*, with a second copy of *astA1* at *attB*(L5) marked with a zeocin resistance cassette transformed with L5 integrating plasmids containing a streptomycin resistance cassette and encoding no gene (empty vector), *astA1*, *astA1-ALFA*, or Mtb-*astA-ALFA* (Rv2699c). **C.** AstA depletion kinetics by CRISPRi. BCG expressing AstA-ALFA and either an ATc inducible nontargeting CRISPRi guide (NT, MGM7860) or a guide targeting AstA (MGM7861) were treated with Atc and samples taken for immunoblotting at 0,44, and 67 hours. Protein lysates were probed by immunoblotting for RpoB (top panel), SigA (middle panel), or ALFA (AstA, bottom panel). The gray rectangles indicate separation of the different membrane sections, but each lane is from a single lysate and membrane. AstA protein is lost by 44 hours of ATc treatment. **D.** Growth arrest kinetics of AstA depletion. Using the same strains as in (C), bacterial density was measured over time and the cultures were back diluted at 45 hours with maintenance of the Atc inducer. Error bars on each curve are SD of biologic triplicates for each time point.

**Figure S2.**
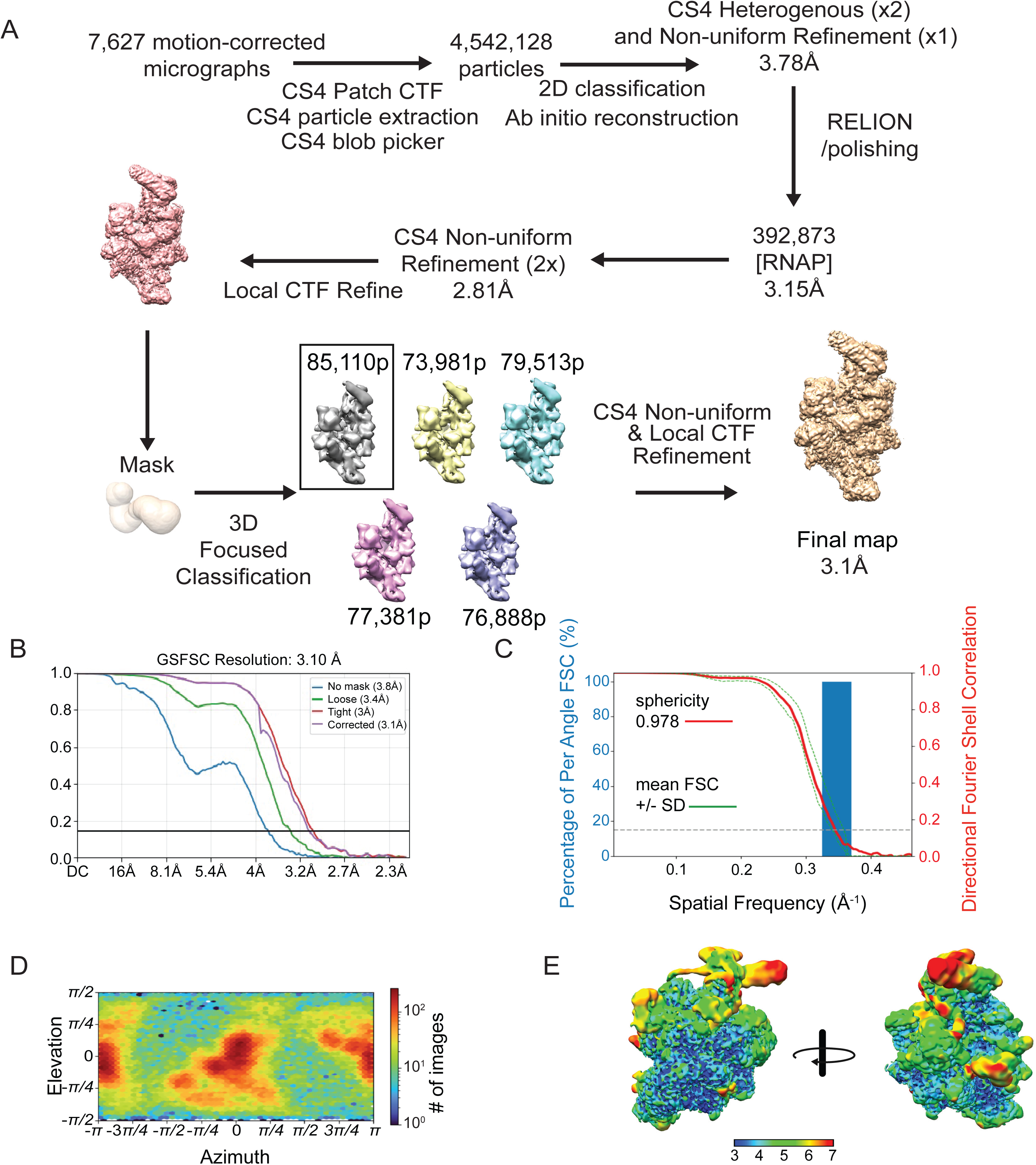
Structural determination of AstA bound to RNAP-holo. **A.** Cryo-EM data-processing pipeline for AstA bound to RNAP-holo. Dose-fractionated, motion-corrected micrographs (n = 7,627) were imported into cryoSPARC4 (CS4)^53^. CTFs were estimated using Patch CTF, followed by particle picking with the CS4 Blob Picker and particle extraction, yielding 4,542,128 particles. Particles were curated by 2D classification and ab initio reconstruction, followed by two rounds of CS4 heterogeneous refinement and one round of Non-Uniform (NU) Refinement (3.78 Å). Particles were polished in RELION ^54,55^ and refined by two further rounds of CS4 NU refinement, yielding a reconstruction of RNAP-holo (n = 392,873 particles; 3.15 Å). Two additional rounds of CS4 NU refinement plus local CTF refinement produced a 2.81 Å map. An *M. tuberculosis* RNAP-holo atomic model [7KIM, without the DNA and WhiB7] was rigidly fit into this map, and a simulated density map for AstA was generated using molmap in UCSF Chimera^56^. This density was segmented using Segger ^57^, and a focused mask around the AstA-occupied region was generated. The 392,873 particles were subjected to focused 3D classification (using this mask) into five classes; the class with the best-resolved AstA density (rv2699c) contained 85,110 particles. This subset was refined by one further round of CS4 NU and local CTF refinement to yield the final map (3.1 Å). **B.** Gold-standard Fourier shell correlation (GSFSC) curve for the final map, indicating an overall resolution of 3.10 Å (FSC = 0.143 threshold)^58^. No-mask (3.8 Å), loose-mask (3.4 Å), tight-mask (3 Å), and corrected (3.1 Å) curves are shown. **C.** Quantification of preferred-orientation bias for the final reconstruction, generated with CS4 orientation diagnostics ^59^: Directional Fourier shell correlation (FSC) analysis, with a sphericity of 0.978. **D.** The Euler angle (viewing-direction) distribution of particles used in the final reconstruction. **E.** 3D local-resolution maps of AstA bound to RNAP-holo, calculated using the blocres algorithm from the Bsoft package ^60,61^ within cryoSPARC v4^53^, colored on a scale of 3–7 Å as indicated. Two views of RNAP-holo/AstA are shown.

**Figure S3.**
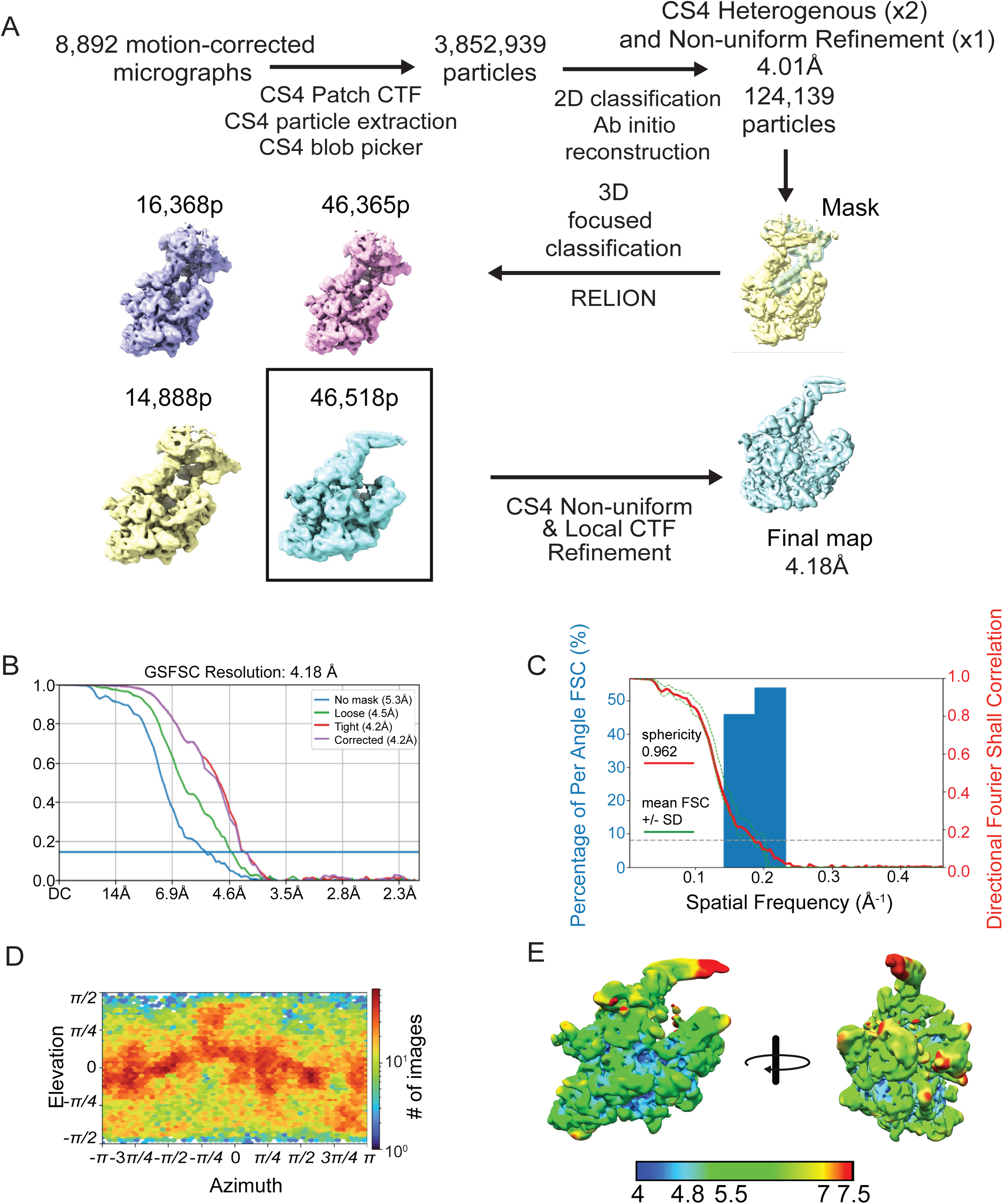
Structural determination of AstA bound to RNAP-core. **A.** Cryo-EM data-processing pipeline for AstA bound to RNAP-core. Dose-fractionated, motion-corrected micrographs (n = 8,892) were imported into cryoSPARC4 (CS4)^53^. CTFs were estimated using Patch CTF, followed by particle picking with the CS4 Blob Picker and particle extraction, yielding 3,852,939 particles. Particles were curated by 2D classification and ab initio reconstruction, followed by two rounds of CS4 heterogeneous refinement and one round of Non-Uniform Refinement (4.01 Å). Next, particles (n = 124,139) were imported into RELION ^54^; 30412051] and focused 3D classification using a mask was performed to exclude RNAP-core dimers (n classes = 4); the class with the best-resolved AstA density contained 46,518 particles. This subset was refined by one further round of CS4 Non-Uniform and local CTF refinement to yield the final map (4.18 Å). **B.** Gold-standard Fourier shell correlation (GSFSC) curve for the final map, indicating an overall resolution of 4.18 Å (FSC = 0.143 threshold)^58^. No-mask (5.3 Å), loose-mask (4.5 Å), tight-mask (4.2 Å), and corrected (4.2 Å) curves are shown. **C.** Quantification of preferred-orientation bias for the final reconstruction, generated with CS4 orientation diagnostics^59^: Directional FSC analysis, with a sphericity of 0.962. **D.** The Euler angle (viewing-direction) distribution of particles used in the final reconstruction. **E.** 3D local-resolution maps of AstA bound to RNAP-holo, calculated using the blocres algorithm from the Bsoft package ^60,61^ within cryoSPARC v4 ^53^, colored on a scale of 4–7.5 Å as indicated. Two views of RNAP-core/AstA are shown.

**Figure S4.**
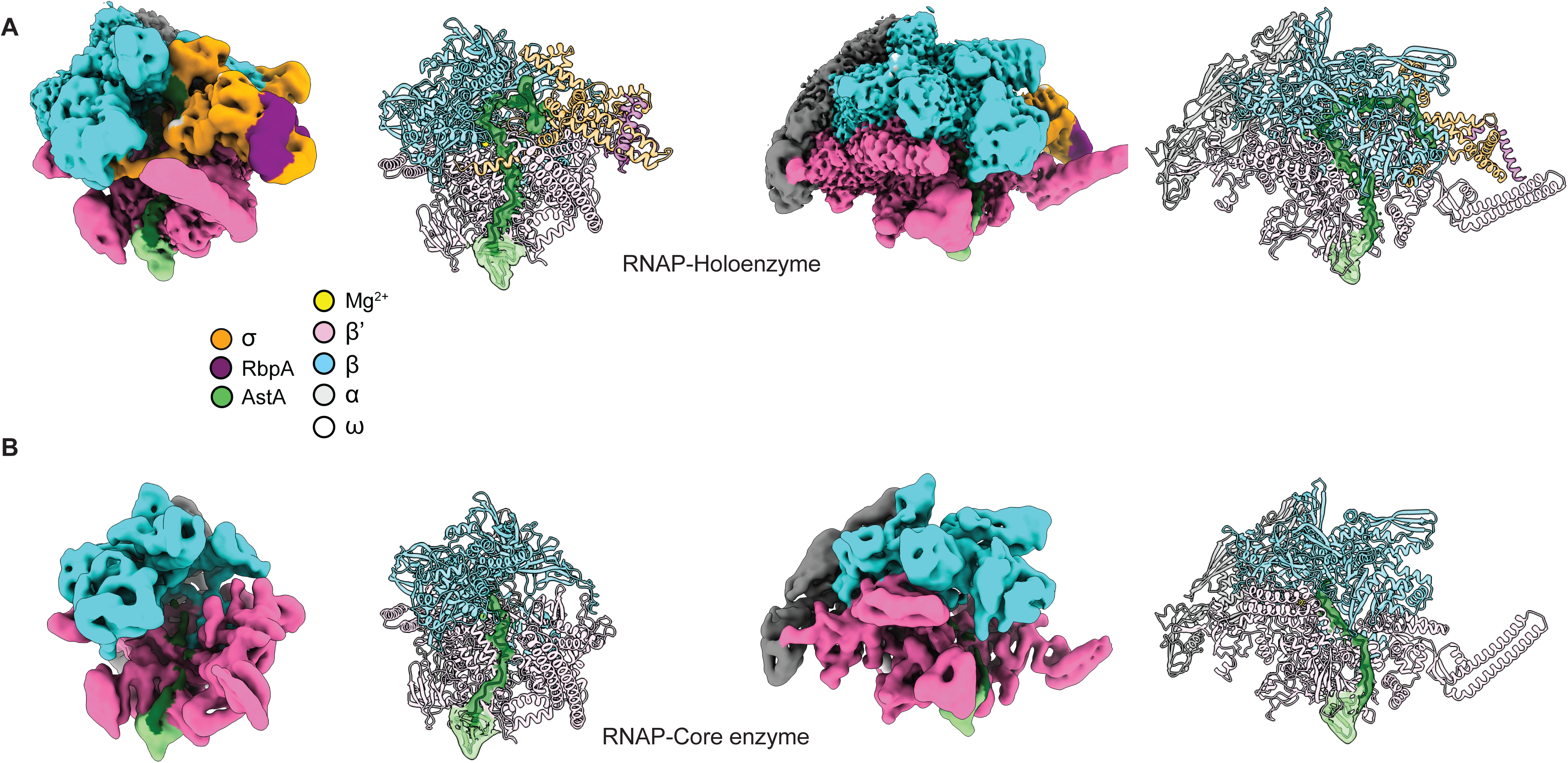
AstA adopts the same binding mode in RNAP-core and RNAP-holo. AstA occupies the same site and follows the same overall path through the main channel in both RNAP-holo (A) and RNAP-core (B), indicating that the additional loop density visible in RNAP-holo reflects the higher resolution of that map rather than a difference in AstA’s binding mode between the two RNAP forms. **A.** Two views of the cryo-EM density map and model of AstA (green) bound to RNAP-holo (solved to a nominal resolution of 3.1 Å). The first five amino acids of the AstA acidic loop were not resolved and are not modeled due to lack of clear density. Although main-chain density (transparent green) was clear for the remainder of the loop, side-chain density was ambiguous for residues 6–39, which were modeled as alanine in the deposited PDB. **B.** Two views of the cryo-EM density map and model of AstA (green) bound to RNAP-core (solved to a nominal resolution of 4.18 Å). The first 34 residues of the AstA acidic loop were not resolved and are not modeled due to lack of clear density. Although main-chain density was clear for the remainder of the loop, side-chain density was ambiguous for residues 35–39, which were modeled as alanine in the deposited PDB.

**Figure S5.**
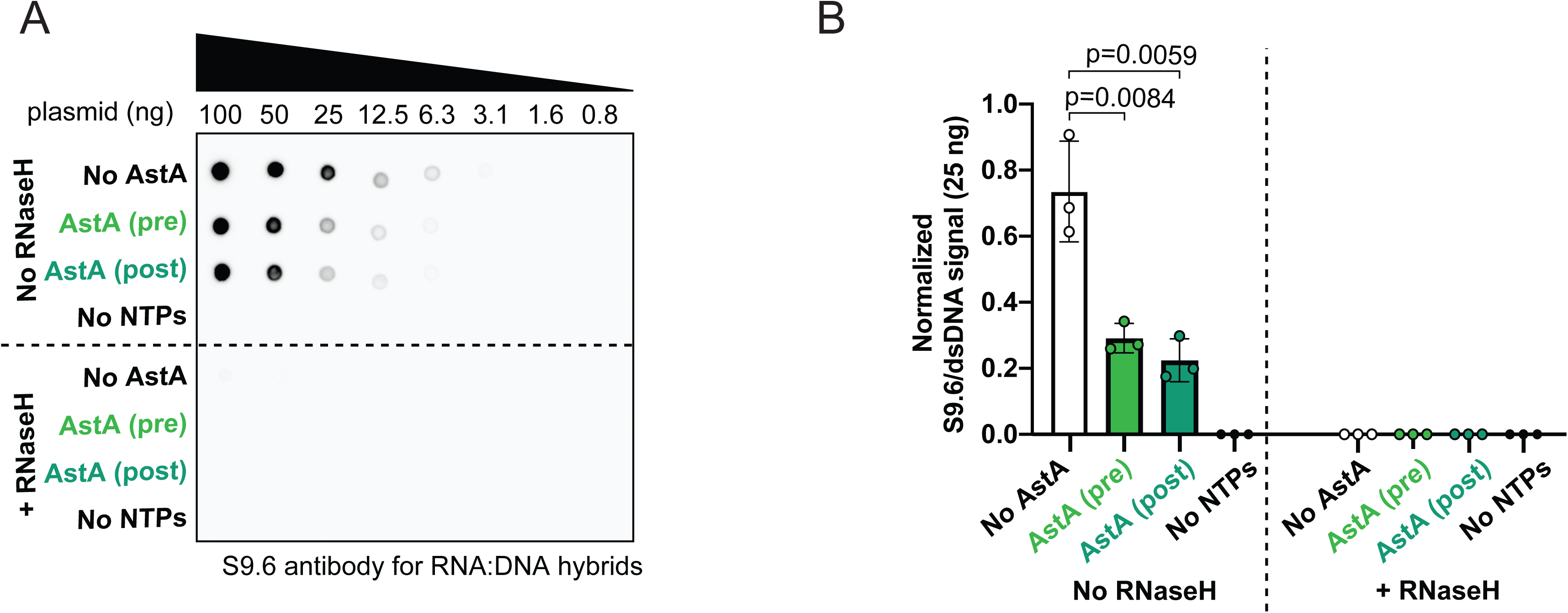
R loop formation by AstA deficient core RNAP *in vitro*. **A.** Dot blot analysis of RNA:DNA hybrid (R-loop) formation, detected with the S9.6 antibody, across a plasmid template DNA dilution series (100–0.8 ng), with or without RNase H treatment prior to blotting. **B.** Quantification of triplicate dot blot signal (S9.6 signal normalized to dsDNA loading control) of at 25 ng plasmid DNA. AstA significantly reduces R-loop signal when added pre- or post-plasmid DNA, in the absence of RNase H (p-values shown; mean ± SD, n = 3); no signal is detected following RNase H treatment.

**Figure S6.**
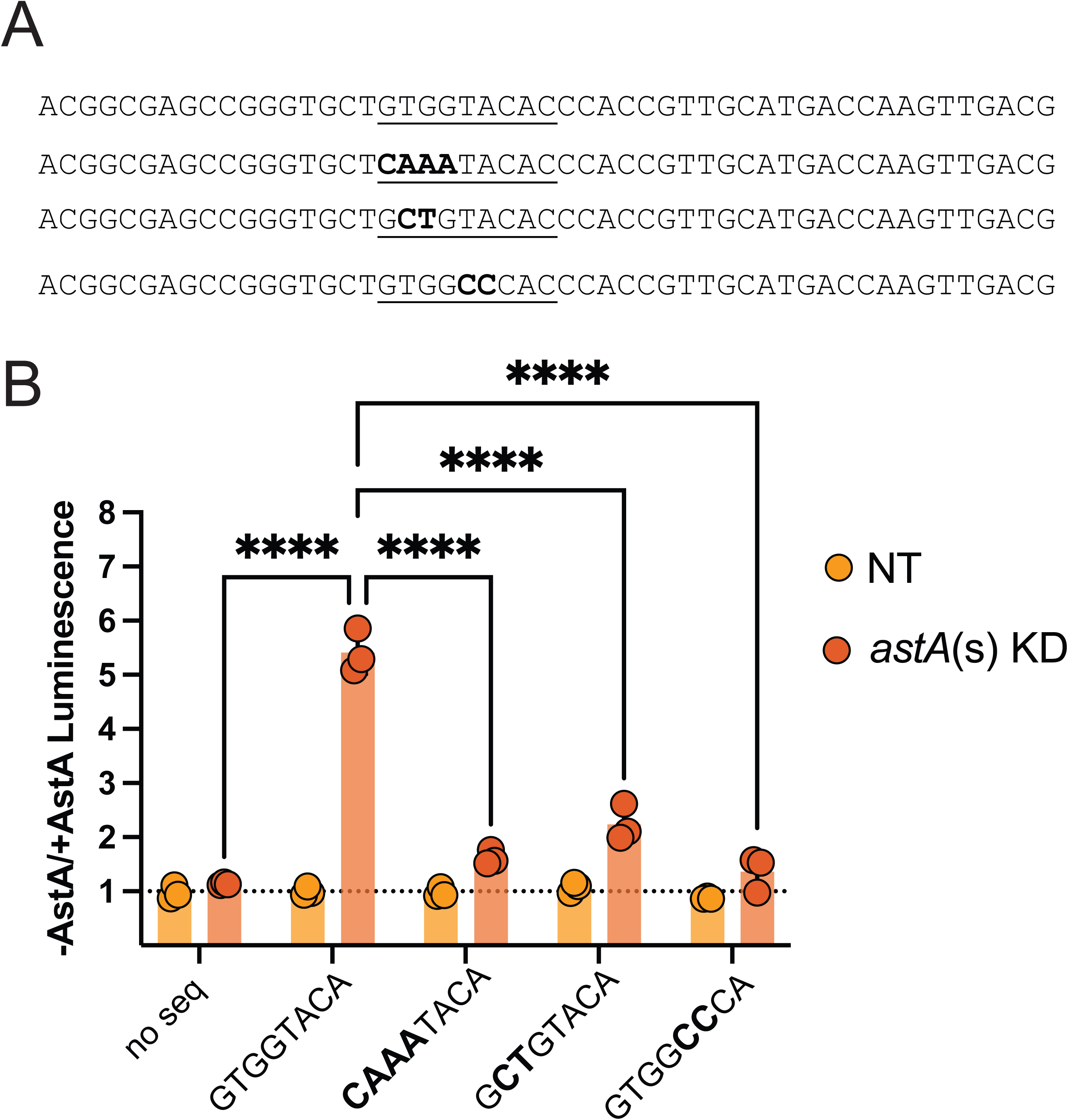
Mutagenesis of cryptic antisense motif. **A.** sequences of tested cryptic promoter sequences with the conserved motif and mutant derivatives underlined. **B.** Nanoluc reporter assays in *M. smegmatis* with the indicated reporter constructs with and without AstA knockdown.

**Figure S7.**
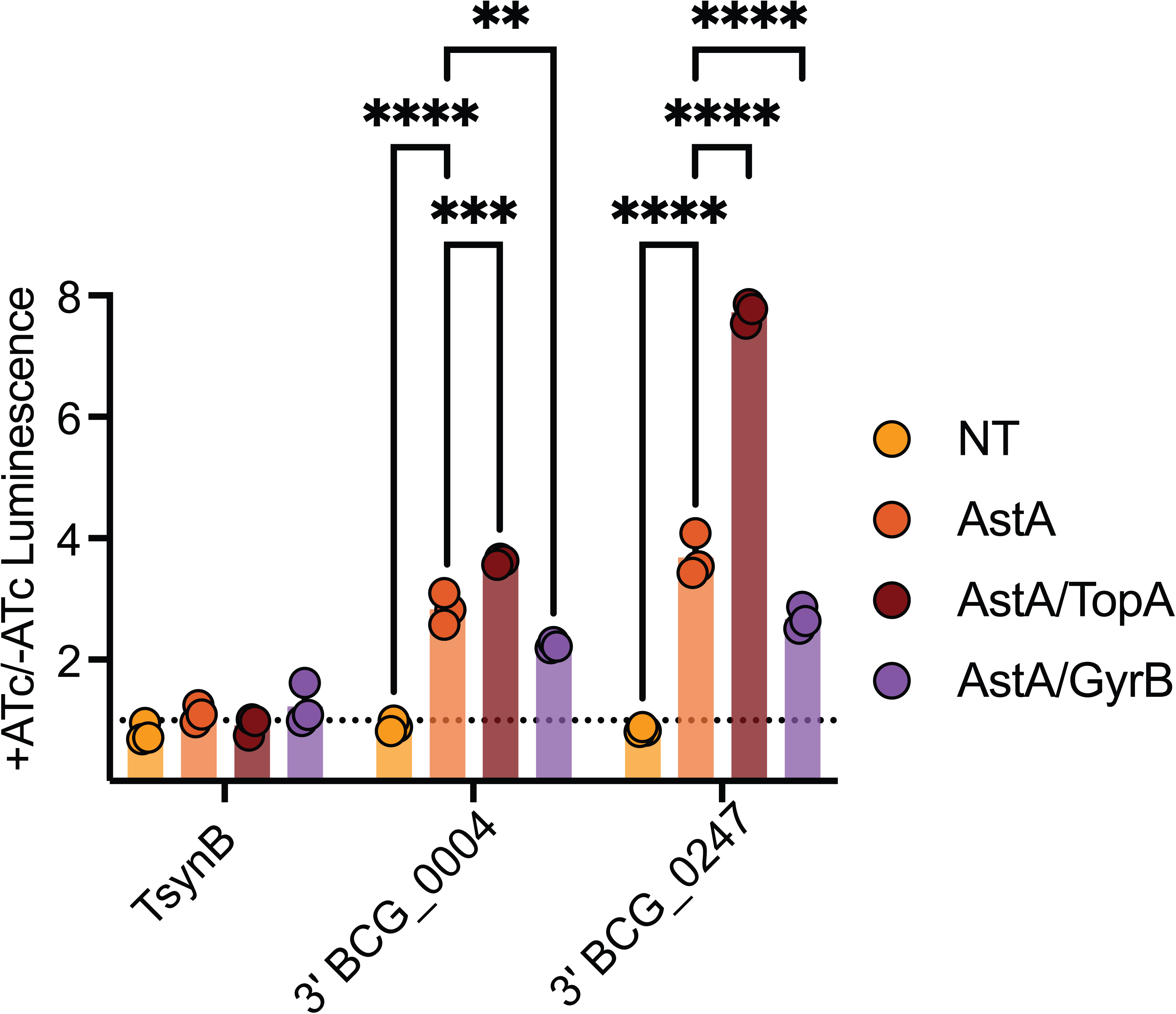
Topological effects on AstA dependent cryptic transcription. Nanoluc reporter assays with the indicated candidate cryptic promoter sequences with nontargeting CRISPRi (NT), AstA knockdown, or AstA knockdown with either topoisomerase A or gyrase B KD.

## SI Tables

**Table S1**: Proximity proteomic results of ALFA-RpoB with and without Rifampin. The log_2_ratios given are of +Rifampin/-Rifampin conditions.

**Table S2:** Proteomic results from BCG-AstA (BCG_2712c) pulldown compared to identical pulldowns of a no ALFA control strain.

**Table S3**: Cryo-EM data collection, model refinement and validation statistics

**Table S4**: Stranded RNAseq analysis of AstA depletion in *M. bovis* BCG.

**Table S5:** TSS Predator analysis of Cappable seq data from AstA depletion in *M. bovis* BCG

**Table S6**: Strains, plasmids, and oligos used in this study

## Supplementary Data Files

File 1 Supplementary_Data_File_1_proteomes.tsv

All 3,981 Actinomycetota reference proteomes retrieved from UniProt (NCBI taxonomy ID 201174).

File 2 Supplementary_Data_File_2_counts_by_taxon.tsv

Proteomes sampled and proteomes carrying PF13834, at three taxonomic ranks.

File 3 Supplementary_Data_File_3_alignment_n4541.fasta

The 4,541 filtered DUF4193 family members, aligned and trimmed to the 100 columns at which M. tuberculosis AstA (Rv2699c) carries a residue, so that every sequence is 100 columns and positions are numbered as in Rv2699c. Headers are UniProt accessions.

File 4 Supplementary_Data_File_4_logo_input_n866.fasta

The 866 sequences used to generate the sequence logo: File 3 reduced to 90% maximum pairwise identity, with AstA retained as the reference. Same 100-column format as File 3.

## Methods

### Growth Conditions, strains, and genetic techniques

*M. smegmatis* strains were cultured in LB with 0.5% glycerol, 0.5% dextrose, and 0.05% Tween 80 (LBsmeg) or Difco Middlebrook 7H9 supplemented with 0.2% glycerol, 10% ADS (0.5% albumin, 0.085% NaCl, and 0.2% dextrose), and 0.05% Tween 80 (7H9). *M. bovis* BCG Pasteur strains were cultured in Difco Middlebrook 7H9 supplemented with 0.2% glycerol, 10% ADS (0.5% albumin, 0.085% NaCl, and 0.2% dextrose), and 0.05% Tween 80 (7H9) or on Difco Middlebrook 7H10 agar plates supplemented with 0.2% glycerol and 10% (wt/vol) Middlebrook oleic acid-albumin-dextrose-catalase (OADC). *M. tuberculosis* Erdman strains were cultured in Difco Middlebrook 7H9 supplemented with 0.2% glycerol and 10% (wt/vol) Middlebrook OADC and 0.05% Tween 80 (7H9) or on Difco Middlebrook 7H10 agar plates supplemented with 0.2% glycerol and 10% (wt/vol) Middlebrook OADC. Sauton’s media was utilized for biotin-free conditions. For transformation, 400μl of cells in 10% glycerol on ice (*M. smegmatis*) or at room temperature (Mtb/BCG) were electroporated in a 2mm cuvette at 2.5kV, 25 μF, 1000 Ω.

### Mutant construction

Mtb Erdman strain with a *rpoBC* chromosomal deletion mutation was generated by specialized transduction utilizing the temperature-sensitive phage phAE87. Mutant strains were confirmed by PCR followed by sequencing. BCG and *M. smegmatis* strains with chromosomal deletions and GFP or ALFA knock ins were made using dsDNA recombineering. All bacterial strains are listed in Table S6.

### Proximity proteomics

Mtb Erdman strains MGM7637 (Δ*rpoBC::hygR attB(L5)::rpoBC strepR pAJF1137*) and MGM7649 (Δ*rpoBC::hygR attB::ALFA-rpoBC zeoR pAJF1137*) were proximity labeled using a modified protocol ^25^. For each strain, 60ml of culture was induced 18h with 50ng/ml anhydrotetracycline (ATc-50) in Sauton’s media to prepare 2-1ml samples. 15 minutes prior to biotin labeling, Rifampin (80μg/ml) or DMSO control was added. After rifampin addition proximity proteomics were done including lysate preparation, streptavidin capture, mass spectrometry and analysis as in Fay et al ^25^ at the MSK Proteomics Core (RRID SCR_027811).

#### On beads protein digestion

The beads were resuspended in 80 μL of 2M Urea, 50 mM Ammonium Bicarbonate (pH 8.5) and reduced with DL-dithiothreitol (DTT) to a final concentration of 1 mM for 30 minutes at 37°C with shaking at 1,100 rpm using a Thermomixer (Thermo Fisher Scientific). Free cysteine residues were alkylated with iodoacetamide (IAA) at a final concentration of 3.67 mM for 45 minutes at room temperature (RT) with shaking at 1,100 rpm in the dark. The reaction was quenched by adding DTT to a final concentration of 3.67mM. LysC (750 ng) was added, and the samples were incubated for 1h at 37°C with shaking at 1,150 rpm. Trypsin (750 ng) was subsequently added, and the digestion proceeded overnight at 37°C with shaking at 1,150 rpm.

Following digestion, samples were acidified to pH <3 by adding trifluoroacetic acid (TFA) to a final concentration of 0.1%. The peptides were desalted using 3-plug C18 stage tips (3M Empore^TM^ high-performance extraction disks). The stage tips were conditioned sequentially with 100 μL methanol, 100 μL of 70% acetonitrile (ACN)/0.1% TFA, and two washes with 100 μL of 0.1% TFA. The acidified peptide digests were then loaded onto the stage tips. The stationary phase was washed with 100 μL of 0.1% formic acid (FA), and the peptides were eluted twice using 50 μL of 70% ACN/0.1% FA. Eluted peptides were dried under vacuum and reconstituted in 12 μL of 0.1% FA, followed by sonication and transfer to autosampler vials. Peptide concentrations were determined using a NanoDrop spectrophotometer (BioTek Synergy H1, Agilent).

The peptides were loaded on a 50 cm analytical column (Thermo Fisher Scientific, ES903), and separated by reversed-phase chromatography using an Easy nLC 1200 liquid chromatography system (Thermo Fisher Scientific) at a flow rate of 0.3 µL/min. The gradient consisted of 1%-30% buffer B over 130 minutes, 30%-90% buffer B over 5 minutes, followed by a 10-minute hold at 90% buffer B. Buffer A consisted of 0.1% FA in HPLC-grade water, and buffer B consisted of 80% ACN containing 0.1% FA.

Mass spectrometry data were acquired on a Lumos Fusion mass spectrometer (Thermo Fisher Scientific) using a data-independent acquisition (DIA) method. The method consisted of one MS1 scan acquired over a scan range of 380-985 m/z AGC at a resolution of 120K, with an automatic gain control (AGC) target of 400000 and a maximum injection time of 50 msec. Fragment ions were acquired using 60 DIA windows using a 10 m/z isolation width at a resolution of 15K and a normalized HCD collision energy of 30%.

Raw data files were processed using Spectronaut version 19.1 (Biognosys) and searched with the PULSAR search engine with a UniProt Mycobacterium tuberculosis Erdman database downloaded on 2023/1/23 (4,222 entries). cysteine carbamidomethylation was specified as fixed modifications, while Methionine oxidation, acetylation of the protein N-terminus and Deamidation (NQ) were set as variable modification. A maximum of two trypsin missed cleavages were permitted. Searches used a reversed sequence decoy strategy to control peptide false discovery rate (FDR), and 1% FDR was set as threshold for identification. Unpaired t-test was used to calculate p-value in differential analysis, volcano plot was generated based on log2FC and q-value (multiple testing corrected p-value using Benjamini-Hochberg method). A q-value of ≤0.05 was considered the statistically significant cut-off.

### Production of NB_ALFA_ affinity resin

Purified NB_ALFA_ (Nanobody_ALFA_) was prepared as previously described. 6ml of 1mg/ml NB_ALFA_ was added to 300mg of NHS-agarose beads (Pierce™ NHS-Activated Agarose, Dry, 26196) and rotated for 18 hours at 4℃. Agarose beads were spun down at 1kg for 1min at 4℃ then supernatant was discarded.

Beads were washed with 12ml TBS, spun 1kg 1min at 4℃ then resuspended in 6ml 1M tris, pH8 and incubated for 30 minutes to quench. Agarose beads were spun 1kg, 1min at 4℃ and washed 6 times with 15ml PBS. Beads were resuspended in a final volume of 6ml PBS at approximately 1mg/ml final concentration of NB_ALFA_ and 3ml packed resin volume.

### DSP crosslinking MS

#### AstA(BCG_2712c) pulldown for Mass Spectrometry

Triplicate 30ml 7H9ADS cultures of BCG Pasteur WT and MGM7737 (BCG_2712c-ALFA (AstA)) were grown to an OD_600_ of 0.5. Strains were pelleted at 3,700 × g for 10 min at room temperature, washed in 2ml of PBStween80m resuspended in 900μl PBS with 25mM DSP (Lomant’s reagent) in DMSO, and incubated with rocking for 30min at room temperature. Crosslinking was quenched with 100μl of 1M Tris, pH8 by rocking for 20min at room temperature, pelleted at 3,700 × g for 2 min at room temperature, washed 3 times with 1ml TBS, 3 times with 1ml PBS, and stored as pellets at -20℃. For lysate preparation, 200μl silica beads and 500μl PBS with protease inhibitors was added to cell pellet tubes on ice then mechanically disrupted in a Biospec bead beater 2x 45 seconds with 5 minutes icing between cycles. Debris and unbroken cells were pelleted by centrifugation at 20,000 x g 1min at 4℃ supernatant saved, and bead pellet reextracted 2X by the same manual disruption procedure. Combined supernatant incubated with 100μl NB_ALFA_-agarose beads in PBS (1mg/ml NB_ALFA_) for 18 hours at 4℃ by rotation. Beads were collected by centrifugation at 400x g for 30 secs, washed with 1.5ml PBS with 0.1% TritonX100 X2, and 4 times with 1ml PBS.

Peptides were prepared as outlined in the proximity proteomics section above and were then separated on a 25 cm column with a 75 mm diameter and 1.7 mm particle size, composed of C18 stationary phase (IonOpticks Aurora 3) using a gradient from 2% to 35% Buffer B over 90 minutes, followed by an increase to 95% Buffer B for 7 minutes (Buffer A: 0.1% FA in HPLC-grade water; Buffer B: 99.9% ACN, 0.1% FA) with a flow rate of 300 nL/min on a NanoElute2 system (Bruker).

MS data were acquired on a TimsTOF HT (Bruker) with a Captive Spray source (Bruker) using a data-independent acquisition PASEF method (dia-PASEF). The mass range was set from 100 to 1700 *m/z*, and the ion mobility range from 0.60 V.s/cm^2^ (collision energy 20 eV) to 1.6 V.s/cm^2^ (collision energy 59 eV ), a ramp time of 100 ms, and an accumulation time of 100 ms. The dia-PASEF settings included a mass range of 400.0 to 1201.0 Da, mobility range 0.60-1.60, and an estimated cycle time of 1.80 seconds. The dia-PASEF windows were set with a mass width of 26.00 Da, mass overlap 1.00 Da, and 32 mass steps per cycle.

Raw data files were processed using Spectronaut version 18.0 (Biognosys) and searched with the PULSAR search engine with a UniProt Mycobacterium bovis BCG Pasteur database downloaded on 2024/01/19 (3,895 entries). cysteine carbamidomethylation was specified as fixed modifications, while Methionine oxidation, acetylation of the protein N-terminus and Deamidation (NQ) were set as variable modification. A maximum of two trypsin missed cleavages were permitted. Searches used a reversed sequence decoy strategy to control peptide false discovery rate (FDR), and 1% FDR was set as threshold for identification. Unpaired t-test was used to calculate p-value in differential analysis, volcano plot was generated based on log2FC and q-value (multiple testing corrected p-value using Benjamini-Hochberg method). A q-value of ≤0.05 was considered the statistically significant cut-off.

### Microscopy

All images were acquired using a Zeiss Axio Observer Z1 microscope equipped with Definite focus, Colibri2.0 and Illuminator HXP 120 C light sources, a Hamamatsu ORCA-Flash4.0 CMOS camera, and a Plan-Apochromat 100×/1.4 numerical aperture oil differential inference contrast (DIC) lens objective.

Zeiss Zen software was used for acquisition and image export. The following filter sets and light sources were used for imaging: GFP (38 HE, Colibri2.0 470 light-emitting diode [LED]), mCherry (64 HE, Colibri2.0 590 LED), Colibri2.0 470 light-emitting diode [LED]), and Hoechst (49, HXP 120 C). For cell staining, 200 μl of culture was used. A final concentration of 200uM Hoechst (Hoechst 33342 Solution (20 mM), ThermoScientific) was added, and cells were incubated for 10 minutes at 37℃. Cells were pelleted by centrifugation at 3,000 × g for 1 min. Supernatant was removed and cells were resuspended in 50 μl of PBS. For single-time-point live-cell imaging, 2 μl of culture was spotted onto a 1.5% low-melting-point agarose pad made in a final concentration of PBS with 0.2% glucose. For pad preparation, agarose was heated to 65°C and poured into a FastWell incubation chamber (Grace Bio-labs, 18×18mm, 1mm depth) pressed onto a 25-mm by 75-mm glass slide. A second slide was pressed down on top, and the setup was allowed to cool at room temperature for 10 min. The top slide was removed, and two microliters of *M. smegmatis* culture was added to the pad then topped with a coverslip (18×18mm, No 1.5).

### Mycobacterial growth curves

Growth curves with were done using a Biotek Neo2 plate reader in 96-well clear, flat bottom plates shaken continuously (orbital, 807 cpm (1 mm)) at 37°C. For *M. smegmatis,* triplicate cultures were prepared at a starting OD600 of 0.025 and grown in 150ul per well in LBsmeg with kanamycin and streptomycin with or without ATc-50ng/ml. A600 reads were taken every 10min. For *M. bovis BCG*, triplicate cultures were prepared at a starting OD600 of 0.05 and were grown in 150ul 7H9ADS with kanamycin with or without ATc-100 ng/ml. A600 reads were taken every 30min. At T45h BCG cultures were diluted back 10-fold in fresh media with or without ATc-100.

### Taxonomic and sequence analyses

AstA homologs were first identified by iterative profile search with jackhmmer^62^ against UniProt Reference Proteomes (release 2025_01) restricted to Bacteria, with a significance threshold of E = 0.01 and BLOSUM62 scoring (gap-open penalty 0.02); all hits recovered were actinobacterial. Family membership and prevalence were then determined independently from the curated Pfam family DUF4193 (PF13834) via InterPro ^27^.

Actinomycetota reference proteomes were retrieved from UniProt (taxonomy ID 201174)^26^ with their taxonomic lineages and BUSCO completeness scores (Supplemental data file 1). Sixteen proteomes with BUSCO completeness below 50% were excluded, leaving 3,965. These proteomes were analyzed for containing PF13834 (AstA). AstA was present in 3,846 of 3,965 (97.0%) reference proteomes.

AstA was confined almost entirely to the class Actinomycetes in 3,839 of 3,851 proteomes (99.7%) and in all 24 orders of the class, except in the class Acidimicrobiia, in which 7 of 12 proteomes carried a family member. AstA was not detected in any of the 76 Coriobacteriia, 16 Thermoleophilia, 6 Rubrobacteria or 3 Nitriliruptoria reference proteomes (Supplemental data file 2). Counts were tabulated and figure 1F was generated in Python 3.13 using Matplotlib 3.11^63^.

To generate the sequence logo, we retrieved and aligned AstA from UniProtKB^26^, yielding 4,576 proteins from 3,723 organisms (some bacteria have two copies of AstA). The retrieved proteins were aligned with MAFFT^64^. Thirty-five truncated or partial proteins were removed by requiring cysteine or histidine at all four zinc-coordinating positions (AstA C73, C76, C95, C98), alignment across at least 40 of the 67 columns of the N-terminal acidic region, and a length of at least 80 residues, leaving 4,541 (Supplementary Data File 3).

The alignment was then trimmed to the 100 columns at which *M. tuberculosis* AstA carries a residue, so that positions are numbered as in Rv2699c. Sequences were reduced to 866 at a 90% identity threshold with CD-HIT^65^ and AstA was used as the first sequence for the reference (Supplementary Data file 4). We generated the logo with WebLogo 3^48^.

### RNAseq and Cappable-Seq

#### RNA isolation

For MGM7860 and MGM7861, 3-100 ml 7H9ADSKan20Strep20 at starting OD_600_ of 0.053 and 0.062, respectively, were prepared. Cultures were grown for 24hrs at 37℃, then 50ml of culture was harvested. 50ml if media was added to a final volume of 100mls 7H9ADSKan20Strep20 and cultures were induced with the addition of ATc-50ng/ml. At 44h incubation with ATc-50, OD_600_ was taken for each of the 6 cultures and another 50ml was harvested. 7H9ADSKan20Strep20 with ATc-50 was added to cultures to normalize culture volume and OD_600_ to 100ml at an OD_600_ 0.2. At T68h, OD_600_ was measured and all cultures between 0.4 and 0.6. 90ml of each culture was harvested by centrifugation, 3,700 × g for 10 min at room temperature, and pellets were transferred in 2ml PBStween80 to 2ml o-ring tube. Cells were spun at 3,700 × g for 2 min and cell pellets resuspended in 1ml Trizol, 250μl silica beads were added, and tubes were incubated for 10 minutes. Trizol lysates were prepared by bead beating 3 times for 45 sec with 5min icing between. Debris and unbroken cells were pelleted by centrifugation at 10 x kg for 5min. 1ml trizol lysate was transferred to a new 2ml o-ring tube and frozen at -80℃. RNA from 1ml trizol lysates was purified using Direct-Zol miniprep kit (Zymo research, R2050) following manufacturer’s protocol and eluted RNA in 100μl nuclease-free water. For RNAseq 1 μg of total RNA was used for ribodepletion using NEBNext® rRNA Depletion Kit (Bacteria) with Beads (E7860S) using manufacturer’s protocol. For Capable-seq 10μg of total RNA was used following the modified protocol from^66^ for labeling, fragmenting, and capturing 5’ ends.

### Library construction and sequencing

After RiboGreen quantification and quality control by Agilent BioAnalyzer, 13-23 ng of enriched RNA (Cappable-seq) or 222-298 ng ribodepleted RNA (RNAseq) underwent library preparation using the RNA Library Prep Kit (Watchmaker catalog # 7BK0002) according to instructions provided by the manufacturer with 8 (RNAseq) or 16 (Cappable-seq) cycles of PCR. Samples were barcoded and run on a NovaSeq X in a PE100 run, using the NovaSeq X 10B Reagent Kit (Illumina). On average, 34 million paired reads were generated per sample. Samples from Cappable-seq were subsequently resequenced for an average of 89M additional reads per sample.

FastQ files were processed using Galaxy^67^ by concatenating lane reads for single R1 and R2 fastQ files. Cutadapt was used to trim reads and Bowtie2 was used to align reads to the BCG genome (NC_008769.1). Bam files were used to generate Wiggle files for forward and reverse reads for each sample for both RNAseq and Cappable-seq. For RNAseq bam files were used to generate separate forward and reverse counts using featurecounts then resulting forward and reverse files were analyzed separately with DESeq2 . Excel was used to assign sense and antisense reads using forward and reverse DESeq2 files and gene orientation. For Cappable-Seq, TSSpredator^38^ (https://tsspredator-tuevis.cs.uni-tuebingen.de/) was used on the most sensitive settings with the wiggle files for each condition (replete and deplete, enriched and non-enriched), BCG genome (NC_008769.1) fasta and gff3 files.

Using log2FC cutoff of >1 and adjusted p<0.05 in the DESeq2 analysis, 957 transcripts were significantly changed in depletion conditions on the antisense strand (512 up/445 down) and 737 on the sense strand (468 up/269 down). Figure 5A plots a more stringently filtered subset of these loci (padj < 0.01, |log₂FC| > log₂3; 279 antisense and 183 sense loci). Circular genome plots were produced in pyCiclize (v1.10.1). The chromosome (NC_008769.1, 4,374,522 bp) was drawn as a single sector with megabase tick marks every 0.5 Mb. Strand-separated DESeq2 (or TSS predator determined cappable seq changes) log2 fold-changes were represented as two concentric bar tracks around the genome, positioned at each gene’s coordinate midpoint: the outer track shows the antisense-strand response and the inner track the sense-strand response.

### Nanoluc reporter assays

Triplicate cultures of reporter strains containing nanoluc reporter plasmids and integrated CRISPRi constructs were prepared at an OD600 of 0.01 and split into 2 cultures and grown for 18hours in LBsmeg with kanamycin and streptomycin with and without ATc-50. OD600 was used to normalize cultures and prepare 150μl of each at an OD600 0.1. 100μl of each normalized culture was transferred to white, clear bottom 96-well plate containing 25μl 1:20 diluted Nano-glo live cell reagent (Promega, N2012). Plates were placed in Biotek Neo2 and shaken (linear, 567 cpm (3 mm)) for 20 seconds prior to reading luminescence (luminescence fiber, gain:100, integration time: 0.2seconds). The ratio of + to – ATc relative luminescence units was calculated for each replicate.

### Protein Purification

#### M. tuberculosis RNAP

*M. tuberculosis* RNAP-core was purified as previously described^68^. Briefly, *M. tuberculosis* RNAP-core was overexpressed in *E. coli* Rosetta2 cells using plasmid pMP61, a kanamycin-resistant plasmid that contains a T7 promoter, followed by *rpoA*, *rpoZ*, a linked *rpoBC* and a His_8_-tag. A single pMP61-transformed Rosetta2 colony was then used to inoculate 200 mL LB broth overnight (with 50 μg kanamycin/mL and 34 μg chloramphenicol/mL), which was then used to inoculate 6L of LB with 50 μg kanamycin/mL and 34 μg chloramphenicol/mL at 37 °C to grow to an OD_600_ of ∼0.3. The temperature was then lowered to 25 °C and the culture was left shaking to an OD_600_ of ∼0.6. Then, RNAP expression was induced by adding 0.1 mM IPTG (Gold Biotechnology # 1248), grown overnight for 16h, and harvested by centrifugation (4000 g, 20 min at 4 °C). Harvested cells were resuspended in lysis buffer (50 mM Tris-HCl, 5% glycerol pH 8.0, 1 mM EDTA, 5mMDTT, 1 mM PMSF and 1 mM protease inhibitor cocktail) and lysed by 3 passages on a French Press (Avestin). The lysate was centrifuged twice (27000 × g, 15 min, 4 °C). Next, Polymin P (PEI, Fisher Scientific # AC178572500) was added to the supernatant to a final concentration of 0.6% (w/v), and the mixture was left stirring for 15 min to precipitate DNA-binding proteins, including RNAP, before being pelleted by centrifugation (11000 × *g*, 15 min, 4 °C). The pellet was then washed three times in TGED Wash Buffer (10 mM Tris-HCl, pH 8.02, 5% v/v glycerol, 0.1 mM EDTA, 5 mM DTT, 300 mM NaCl) to remove non-target proteins. Upon centrifugation (11000 × g, 15 min, 4 °C), RNAP was eluted from the pellet using Elution Buffer (10 mM Tris-HCl, pH 8.02, 5% v/v glycerol, 0.1 mM EDTA, 5 mM DTT, 1 M NaCl). Next, RNAP was precipitated overnight at 4 °C using 3.5 g/L pulverized (NH_4_)_2_SO4. Upon centrifugation (11000 × g, 40 min, 4 °C), the precipitate was dissolved in Nickel buffer A (20 mM Tris pH 8.0, 5% glycerol, 1 M NaCl, 5 mM β-mercaptoethanol, 10mM imidazole) and loaded onto two HisTrap FF 5 mL columns (GE Healthcare Life Sciences) washed with Nickel buffer A. RNAP was eluted from the column with Nickel buffer B (20 mM Tris pH 8.0, 5% glycerol, 1 M NaCl, 5 mM β-mercaptoethanol, 250 mM imidazole). Lastly, eluted RNAP was run over a gel filtration column (HiLoad Superdex 26/600 200 pg) in Gel Filtration buffer (10mM Tris pH 8.0, 5% glycerol, 0.1mM EDTA, 500mM NaCl, 5mM DTT). Eluted samples were flash frozen in liquid nitrogen and stored in -80 °C.

#### M. tuberculosis σ^A^–RbpA

*M. tuberculosis* σ^A^–RbpA was purified as previously reported^20^. Briefly, His12-tagged *M. tuberculosis* σ^A^ in the pCDFDuet-1 vector (Novagen) and untagged *M. tuberculosis* RbpA in the pET-21C vector (Novagen) were co-transformed and overexpressed in *E. coli* BL21(DE3) cells (Novagen). Protein production was induced with 0.5 mM IPTG overnight at 18*°C* followed by protein purification using Ni2+-affinity chromatography. Following elution, the complex was dialyzed, and the His-tag was cleaved with precision protease. The cleaved complex *was* further purified by a second Ni2+-affinity column followed by size exclusion chromatography (SuperDex-200 16/16, GE Healthcare Life Sciences). Eluted samples were flash frozen in liquid nitrogen and stored in -80 °C until usage.

#### M. tuberculosis CarD

*M. tuberculosis* CarD was overexpressed as previously described (PMID: 28468). Briefly, Mtb CarD was overexpressed in BL21(DE3) (Novagen) cells using a pET SUMO vector (Invitrogen). Expression was induced with 1 mM IPTG for 4 h at 28 °C. The overexpressed protein purification was performed using a Ni2+-affinity chromatography. The eluted protein was then cleaved with the SUMO protease, ULP1 (Invitrogen # 12588018) and re-loaded onto a Ni2+-affinity column. The flow-through was further purified by size exclusion chromatography (Superdex 200, Cytiva), aliquoted and snap frozen.

#### M. tuberculosis AstA

*M. tuberculosis* AstA was overexpressed in Rosetta (DE3) (Novagen) cells using a pET SUMO vector (Invitrogen). Expression was induced with 1 mM IPTG overnight at 18 °C. The overexpressed protein purification was performed using a Ni2+-affinity chromatography with binding buffer (20 mM Tris pH 8.0, 0.5 M NaCl, 2 mM β-mercaptoethanol, 5 mM Imidazole pH 8.0, 5% glycerol, 10 μM ZnCl_2)_. The elution was done with binding buffer but with 500 mM Imidazole pH 8.0). The eluted protein was then cleaved with the SUMO protease, ULP1 (Invitrogen # 12588018) and loaded onto a Ni2+-affinity column. The flow-through was further purified by size exclusion chromatography (Superdex 200, Cytiva), aliquoted and snap frozen for storage and further use.

### cryoEM of *M. tuberculosis* RNAP-core and RNAP-holo with AstA

#### Preparation of complexes for cryo-EM

*M. tuberculosis* core RNAP was dialyzed overnight into cryo-EM buffer (20 mM Tris pH 8.0, 150 mM KGlu, 5 mM MgCl_2_, 2.5 mM DTT), concentrated and combined with AstA (1:3 molar excess). The complex was incubated at 37 °C for 15 minutes before applying it to the grids. When RNAP-holo was used, Mtb core was combined with σ^A^ -RbpA followed by size exclusion chromatography (Superose 6 Increase 10/300 GL column (Cytiva). Upon concentration of the complex (12 μM), AstA was added in 3x molar excess and incubated at 37 °C for 15 minutes before applying it to the grids.

#### Cryo-EM grid preparation

Glow-discharged C-flat holey carbon grids (CF-1.2/1.3-4Au, Photochips, Morrisville, NC) were used for cryoEM imaging. 3.5 μL of the sample (see above) was mixed with OG (final 0.1% (w/v); n-Octyl-b-D-Glucoside, Anatrace # O311) and applied to the grid. Using a Vitrobot Mark IV (Thermo Fisher Scientific Electron Microscopy, Hillsboro, OR), grids were then blotted and plunge frozen into liquid ethane with 100% chamber humidity at 22 °C.

#### Cryo-EM data acquisition and processing

Grids were imaged using a 300 keV Titan Krios (Thermo Fisher Scientific Electron Microscopy) equipped with a K3 Gatan direct electron detector. Cryo-EM data collection was facilitated by SerialEM, and details of the collection parameters can be found in Table S3. The cryo-EM pipeline applied for data processing is visualized in Figures S2 and S3. For data processing, dose-fractionated movies were first gain-normalized, drift-corrected, summed, and dose-weighted using MotionCor2^69^. Motion-corrected micrographs were then imported into cryoSPARC4 (CS4)^59^. Next, we estimated the Contrast Transfer Function (CTF) for each summed image using Patch CTF estimation. CS4 Blob Picker was used to pick particles, and particles were extracted in CS4 (box size 250 pixels for dataset of RNAP core/AstA or box size 300 pixels for dataset of RNAP holo/AstA). An ab-initio model was generated and used as a 3D template. For the processing of the data with RNAP core and AstA, two rounds of heterogeneous refinements were performed in CS4 to curate and classify [junk] and [RNAP] particles. Mask around dimer RNAP core was used in particle subtraction in RELION^70^. We then used the remaining, curated particles for class 3D focused classification in RELION to separate monomer RNAP from dimer RNAP. Particles that contained only monomer RNAP were refined using CS4 non-uniform refinement and local CTF refinement. For data processing with holo RNAP with AstA, particles were classified in two rounds of heterogeneous refinement and class that contained RNAP was subjected to non-uniform and Bayesian polishing in RELION. Polished RNAP particles were refined using CS4 non-uniform refinement and local refinement. Mask around AstA was used to perform particle subtraction in CS4. Subtracted particles were used in 3D classification in CS4 with mask around AstA. The class that contained AstA density was further refined in non-uniform and local CTF refinements. Nominal resolutions were determined by using the gold-standard FSC 0.143 cutoff^58^.

#### Model building, refinement, and validation

*The Mtb* RNAP cryo-EM structure (PDB ID: 7KIM) was manually fitted into the cryo-EM density map using UCSF Chimera^56^ as an initial model of the complex. For real space refinement, rigid body refinement was followed by all-atom refinements with Ramachandran and secondary structure restraints in PHENIX^71^. Refined models were analyzed and modified in Coot^72^. Quantification of orientation bias was done using CS4 orientation diagnostics^53^. Histogram and directional FSC plot of core RNAP/AstA or holo RNAP/AstA were calculated by 3DFSC^59^. The maps represented local resolution calculations were generated in ChimeraX using local resolution and local filtered maps from CS4.

Data processing, model building and structural analysis software were accessed from SBGrid^6^.

### Native MS analysis

Aliquots of frozen *M. tuberculosis* RNAP holoenzyme complex (α , β, β′, ω, σA, and RbpA) and AstA samples were thawed and buffer-exchanged twice into 150 mM ammonium acetate pH 7.5, 0.01% Tween-20 using Zeba microspin desalting columns with a 7-kDa molecular weight cutoff (Thermo Scientific). 1 µM of RNAP-holo and 1 µM AstA were mixed and incubated at RT for 5 min. For DNA competition experiments, 1 µM promoter dsDNA was then added to the RNAP holo-AstA mixture immediately before native MS analysis.

For MS characterization, a 3-µL aliquot of the sample was loaded into a gold-coated quartz capillary tip that was prepared in-house and then electrosprayed into an Exactive Plus with extended mass range (EMR) instrument (Thermo Fisher Scientific) with a static direct infusion nanospray source^73^. The typical nMS parameters included spray voltage, 1.22 kV; capillary temperature, 150 °C; in-source dissociation, 10 V; S-lens RF level, 200; resolving power, 8,750 at *m/z* of 200; AGC target, 1 × 10^6^; maximum injection time, 200 ms; number of microscans, 5; total number of scans, at least 100. Additional nMS parameters were injection flatapole, 8 V; interflatapole, 4 V; bent flatapole, 4 V; high energy collision dissociation (HCD), 200 V; ultrahigh vacuum pressure, 5.5 – 6.3 × 10^−10^ mbar. Mass calibration in positive extended mass range mode was performed using cesium iodide. Mass spectra were acquired continuously in real-time mode until no further changes in the spectral pattern were observed. For data processing, the collected nMS spectra were visualized using Thermo Xcalibur Qual Browser (v. 4.2.47). Spectral deconvolution was performed using UniDec v. 4.2.0 ^74,75^ with the following general parameters: Gaussian smoothing: 5; background subtraction: (curved, 10); smooth charge state distribution, enabled; peak shape function, Gaussian; Degree of Softmax distribution (beta parameter): 10.

The expected masses for the component proteins of the *M. tuberculosis* RNAP holoenzyme complex include α: 37,706.4 Da, fused β and β’: 277,907.0 Da (N-terminal methionine removed, includes two Zn^2+^ ions with each ion coordinated to four cysteines and one Mg^2+^ ion), ω: 11,768.1 Da (N-terminal methionine removed), σ^A^ (58,091.5 Da) and RbpA (12,840.5 Da). The expected mass for AstA (with one bound Zn^2+^ and four deprotonated Cys) is 11,064 Da. The promoter DNA used include WT p*AP3* (55,493.1 Da) and mutant p*AP3* (55,496.1 Da) The observed mass deviation from the MS measurements of the observed complexes and subcomplexes (calculated as the % difference between the measured and expected masses relative to the expected mass) ranged from 0.01 – 0.12%.

### Fluorescence-based transcription assays

Transcription was measured using a modified version of a previously described fluorescent-aptamer-based transcription assay^34^. First, a DNA gBlock containing the AP3 promoter (-80 to +4), C-less cassette, the spinach mini-RNA sequence, a Mtb terminator (*rrf*) and the MangoIV RNA sequence was synthesized by Integrated DNA Technologies and amplified with M13 forward and reverse primers and PCR-purified (Table S6). Second, a DNA gBlock containing the *argC* promoter (-106 to +3), C-less cassette, spinach mini-RNA sequence, a Mtb terminator (rrf) was synthesized by Integrated DNA Technologies and amplified with M13 forward and reverse primers and PCR-purified. Then, 50 nM of Mtb WT RNAP holoenzyme and CarD (1 μM) were mixed in transcription buffer (20 mM Tris HCl, pH 7.9, 50 mM KGlu, 10mM MgCl_2_, 1 mM DTT and 5 μg/ml bovine serum albumin). When AstA was present in the reaction, 1 μM was added to the RNAP holoenzyme. Then, the amplified DNA was added (10 nM) to each tube, and the samples were incubated for an extra 15 minutes at 37 °C to allow RNAP open complex formation. Then, RNAse inhibitor (0.4U/μL; Thermo Scientific # EO0381), 3,5-DiFluoro-4-Hydroxy Benzylidene Imadazolinone (DFHBI; Sigma Aldrich # SML1627; 20 μM), a GFP fluorophore mimic activated by binding to the spinach aptamer, were added to the mix and the reactions were transferred to a flat black 384-well plate (Greiner #781209). Transcription was initiated by adding NTPs (500 μM ATP+CTP+GTP+UTP) to each well. Next, each reaction was imaged every 30 seconds for a total of 30 minutes inside Tecan Spark plate reader kept at 37 °C. The DFHBI fluorescence signal was read at excitation 440±15nm excitation, 490±15nm emission, gain 150. The measured fluorescence was then plotted in GraphPad Prism and analyzed using the “simple linear regression” function.

### *In vitro* transcription assays

RNAP-holo was reconstituted by incubating RNAP-core (0.5 µM final) with σA (2.5 µM final) at 37°C for 15 min, followed by incubation with CarD (2.5 µM final; a transcription factor that enhances *M. tuberculosis* transcription ^76^) at 37°C for 5 min. In the “pre AstA” condition, RNAP-core or RNAP-holo (with CarD) was incubated with AstA (2.5 µM final) at 37°C for 5 min, followed by incubation with template plasmid (2070 bp, 94 nM final) for 15 min. In the “post AstA” condition, RNAP-core or RNAP-holo (with CarD) was incubated with template plasmid (2070 bp, 94 nM final) for 15 min, followed by incubation with AstA (2.5 µM final) at 37°C for 5 min. NTPs (ATP, UTP, CTP, and GTP; Promega, 500 µM each) were added and samples incubated at 37°C for 40 min in transcription buffer (20 mM Tris-HCl pH 8, 50 mM KGlu, 10 mM MgCl , 1 mM DTT, 5 µg/mL BSA); reaction volumes were 10 µL. Samples were then treated with rifampicin (10 µM) to halt initiation of new transcripts, followed by treatment with Turbo DNase (Invitrogen, 6 units per reaction) to fully digest all DNA substrate and allow accurate detection and measurement of RNA. Turbo DNase digestion and any residual RNAP enzymatic activity were stopped by adding EDTA (15 mM final; total reaction volume 20 µL). RNA was extracted using the RNA Clean and Concentrator kit (Zymo Research, 10 µL elution) prior to measurement with a Qubit fluorometer using the Qubit HS RNA kit (Invitrogen).

### Dot blots

*In vitro* transcription with RNAP-core (0.5 µM final) was performed to produce R-loops. Reactions were set up as described in the *In vitro transcription assays section*. After rifampicin treatment, the samples were split in half. One half was treated with RNase H (7.5 units; New England Biolabs) at 37°C for 20 min; EDTA (15 mM final) was then added to all samples to stop RNase H activity and any residual RNAP enzymatic activity. The other half was left untreated to keep RNA:DNA hybrids intact. Samples were serially diluted 1:2 (50, 25, 12.5, 6.3, 3.1, 1.6, 0.8 ng) and spotted (2 µL) onto positively charged Brightstar-Plus nylon membranes (Invitrogen). After 3 min drying, membranes were UV-crosslinked on the “auto-crosslink” setting (1,200 µJ × 100; Stratagene Stratalinker). Membranes were blocked in 5% milk in TBS-T for 30 min, then incubated with primary antibody (S9.6 or dsDNA antibody) for 30 min at room temperature, washed three times (5 min each) in TBS-T, incubated with secondary antibody (anti-mouse, HRP) for 30 min at room temperature, and washed three more times in TBS-T. Blots were developed with SuperSignal West Pico PLUS Chemiluminescent Substrate (Thermo Scientific) and imaged on a ChemiDoc system (Bio-Rad).

### Dot blot quantification

Dot blot signal was quantified in ImageJ from the raw .tif file, with background signal subtracted from each dot. The R-loop signal values were normalized to the no NTP and no RNase H dsDNA antibody sample (by dividing the R-loop signal values by the no NTP and no RNase H dsDNA values). An unpaired t-test yielded p = 0.0084 for −AstA vs. +AstA (pre) and p = 0.0059 for −AstA vs. +AstA (post). Values were plotted in GraphPad Prism.

## Data and Code Availability

CryoEM data are deposited in PDB and EMDB under accession numbers PDB:39QM and EMD-79696. Proteomic data is deposited in the PRIDE under accession numbers PXD085441 (reviewer token: YKTYT615ZCpk) and PXD085330 (reviewer token: xX2ZPttFQq08).

RNA sequencing and cappable sequencing data is deposited in SRA under GEO accession (BioProject: PRJNA1558048, reviewer link: https://dataview.ncbi.nlm.nih.gov/object/PRJNA1558048?reviewer=4m7q70884pa6sqvm2hi86cs3ou)

## Use of AI technologies

Claude Science (v0.1.15-dev, build aa553de; Anthropic) using the Claude Opus 5.5 model was used for drawing circular expression plots using the pyCiclize package using RNAseq and cappable seq data generated outside of Claude as noted in the methods as well as manuscript proofreading and checking for internal consistency. The authors used Claude (Opus 5.5; Anthropic) to assist with the taxonomic and sequence analyses of AstA. After using these tools, the authors reviewed and edited the content as needed and independently validated the searches and alignments pipeline and results.

---

**Table S3:** Cryo-EM data collection, model refinement and validation statistics.

|  | Mtb_holo_rv2699c | Mtb_core_rv2699c |
|  | PDB: pending | PDB: pending |
|---|---|---|
| Data collection and processing |  |  |
| Magnification | 64,000 | 81,000 |
| Voltage (kV) | 300 | 300 |
| Electron exposure (e-/Å2) | 60.102 | 50 |
| Defocus range (µm) | -1.31 to - 4.47 | -1 to -2.5 |
| Pixel size (Å) | 1.076 | 1.0825 |
| Symmetry imposed | C1 | C1 |
| Initial particle images (no.) | 4,542,128 | 3,852,939 |
| Final particle images (no.) | 85,110 | 46,518 |
| Map resolution (Å) FSC threshold 0.143 | 3.07 | 4.2 |
| Map resolution range (Å) | 3-7 | 4-7.5 |
| Refinement |  |  |
| Initial model used (PDB code) | 7KIM | 7KIM |
| Model resolution range (Å) | 3-7 | 4-7.5 |
| Map sharpening B factor (A2) | 81.6 | 165.2 |
| Model resolution (Å) FSC threshold 0.5 | 3.29 | 4.9 |
| Model composition |  |  |
| Non-hydrogen atoms | 53,614 | 46,596 |
| Protein residues | 3,450 | 3,020 |
| Ligands | 4 (Zn: 3 - Mg: 1) | 4 (Zn: 3 - Mg: 1) |
| B factors (A<sup>2</sup>) |  |  |
| Protein | 74.60 | 308.84 |
| Ligands | 115.47 | 495.35 |
| R.m.s. deviations |  |  |
| Bond lengths (Å) | 0.005 | 0.005 |
| Bond angles (o) | 0.705 | 0.737 |
| Validation |  |  |
| MolProbity score | 1.86 | 1.93 |
| Clashscore | 3.79 | 6.55 |
| Poor rotamers (%) | 2.77 | 2.16 |
| Ramachandran plot<sup>i</sup> |  |  |
| Favored (%) | 94.78 | 95.54 |
| Allowed (%) | 5.01 | 4.33 |
| Outliers (%) | 0.20 | 0.13 |

<sup>i</sup> Ramachandran plot parameters calculated in PHENIX.

